# A Cosine-Similarity Disease Score Quantifies Cell-Level Alzheimer’s Disease Severity Across Independent Brain Cohorts

**DOI:** 10.64898/2026.11.30.770139

**Authors:** Danish Anwer, Nicola Pietro Montaldo, Marvin Reich, Viktoria Philine Wagner, Tony Wyss-Coray, Hilde Loge Nilsen, Annikka Polster

**Author notes:** Correspondence (D.A.), (A.P.).

## Abstract

Single-cell transcriptomics of Alzheimer’s disease (AD) is commonly analyzed using donor-level analyses wherein every cell from a donor is equally representative of that donor’s disease status. This obscures cellular heterogeneity within and between individuals and how affected each cell is by the disease. Here we introduce a cosine-similarity transcriptional disease score capturing cell-level heterogeneity in disease state that donor-level labels cannot resolve. This is achieved by comparing each cell’s transcriptional profile to a pre-defined disease-positive and a disease-negative reference states, capturing cell-level heterogeneity in disease state that donor-level labels cannot resolve. We built the references entirely from the Seattle Alzheimer’s Disease Brain Cell Atlas (SEA-AD; Dementia versus no dementia) and use them to score every cell of an independent atlas, derived from the well-characterized Religious Orders Study/Memory and Aging Project (ROSMAP) (427 donors, ∼1.69 million cells, 52 CellTypist subtypes). This ensures that the scored donors never contribute to their own reference. Cells from donors with clinical AD dementia (cogdx 4, n = 144) score higher than cells from cognitively unimpaired donors (cogdx 1, n = 146) in all 52 subtypes, significantly in 51 of 52 (FDR < 0.05). The score also increases across the six-level clinical diagnosis scale and independently tracks with postmortem neuropathology, including histologically quantified tau tangle density, neuritic plaque burden, and Braak stage, as well as with antemortem cognitive measures, including longitudinal cognitive decline and last-visit MMSE. It is also negatively correlated with presynaptic vesicle-capture and SNARE proteins, and it reproduces the canonical AD transcriptomic signature in six orthogonal bulk-tissue assays of the same donors. Reversing the design, references built from ROSMAP discriminate SEA-AD donors with and without dementia in 50 of 52 subtypes (global AUC 0.75), rise with AD neuropathologic change and separate severely affected donors (AUC 0.95), and recover largely the same driver genes and pathways. Whereas earlier approaches could only separate AD from healthy controls, this method enables the investigation of contributions of individual cell types and cell populations to disease dynamics within individual patients.

**Highlights:** • A cosine-similarity disease score captures cellular heterogeneity in Alzheimer’s disease and MCI across 51 brain cell subtypes (AUC > 0.5).

• The score tracks established AD biomarkers such as tau and amyloid-β plaque pathology, Braak stage, cognitive-decline slopes and last-visit MMSE, and is negatively correlated with presynaptic capture/SNARE proteins.

• The score reproduces the canonical AD bulk-tissue signature across six ROSMAP bulk assays.

• Reversing the design (ROSMAP as reference, SEA-AD as test) replicated the score in 50 of 52 cell types, tracked brain pathology, and highlighted the same genes and pathways, supporting its robustness.

## Introduction

Alzheimer’s disease (AD) is heterogeneous in both its inter-individual and intra-individual presentation: donors carrying a comparable burden of amyloid-β plaques and neurofibrillary tau tangles differ markedly in the rate of their cognitive decline (Richardson et al., 2025), and within a single donor, transcriptional dysfunction progresses nonuniformly across cell types and individual cells rather than uniformly across the tissue (Mathys et al., 2019). Understanding this heterogeneity at the level of individual cells, rather than at the level of donor diagnosis alone, presents an opportunity for uncovering disease mechanisms and for precision-medicine approaches that depend on identifying which cells and which molecular states within those cells are disease-relevant. The emergence of large-scale single-cell RNA-sequencing (scRNA-seq) atlases of the aged and AD-affected human cortex, spanning hundreds of donors, offers an opportunity to characterize this heterogeneity directly (Mathys et al., 2019; Mathys et al., 2023; Gabitto et al., 2024).

Previous analyses of these cohorts nonetheless remain centered on binary case/control comparisons at the donor level, implicitly treating all cells from a donor as equally representative of that donor’s diagnosis. A transcriptional disease score addresses this limitation directly: rather than inheriting a single label from its donor of origin, each cell is assigned a continuous measure of how closely its transcriptional state resembles reference cells from disease-positive versus disease-negative donors, distinguishing, in principle, which cells within a donor look diseased from those that do not. This approach is consistent with a broader recognition that disease-associated cell states are not uniformly distributed across a donor’s tissue: disease-associated microglial states arise specifically in the vicinity of plaques and tangles rather than throughout the tissue (Keren-Shaul et al., 2017), and neighborhood-resolved approaches to differential abundance have shown that disease- and age-associated states are better captured as local, overlapping neighborhoods on a transcriptional manifold than as discrete, uniformly affected clusters (Dann et al., 2022). At the donor level, individuals with comparable pathological burden can differ markedly in cognitive outcome, and some meet pathological criteria for AD yet retain normal cognition, a phenotype termed cognitive resilience (Morgan & Carlyle, 2024). Heterogeneity also extends to cells within the same brain, where particular subpopulations are more strongly associated with pathology than others (Mathys et al., 2019). A single donor-level label therefore cannot indicate which cells within a donor carry a disease-associated state and which remain healthy-like. This motivates a continuous, cell-level readout of disease state. By comparing how disease-associated cells differ from healthy-like cells, novel therapeutic targets could be identified. Restricting differential expression and pathway analyses to the transcriptionally disease-associated cells within a donor, rather than averaging over the donor’s entire cell population, should also increase power to detect disease-relevant molecular changes that are otherwise obscured by the many unaffected cells present even in pathologically confirmed AD tissue.

Addressing the limitation of binary case/control comparisons, we developed a transcriptional disease score based on cosine similarity between a cell’s transcriptional profile and reference profiles built from clinically defined AD disease-positive (AD) and disease-negative subjects (NCI). The score tracks graded clinical and neuropathological severity in both cohorts and, in ROSMAP, agrees with independent protein-level and bulk-tissue measurements from the same donors.

## Results

### The single-cell Alzheimer’s disease score captures dementia-associated cell states across independent cohorts

To test whether a disease reference learned in one cohort can identify AD-associated states in another, we built reference vectors from SEA-AD donors with and without dementia and scored every ROSMAP cell. We then averaged the disease scores per donor within each of the 52 subtypes, which allowed comparison with donor-level clinical diagnosis (Figure 1A,B). In the raw per donor mean disease score, the sequencing batch was the dominant confounder, explaining on average 8.2% of per-cell-type score variance and showing a significant association with the score in 16 of 52 subtypes. ComBat correction, fitted across all 427 donors’ mean disease scores with clinical diagnosis included as a covariate, reduced batch-explained variance to 1.3% and removed the batch association in every subtype (0 of 52). Critically, the disease signal itself was largely unaffected: mean AUC across subtypes shifted only marginally from 0.642 to 0.644, the global (all-subtype) score AUC from 0.66 to 0.67 (Figure 1G), and 51 of 52 subtypes remained significant at FDR < 0.05 (51 before correction; Table S1).

**Figure 1.**
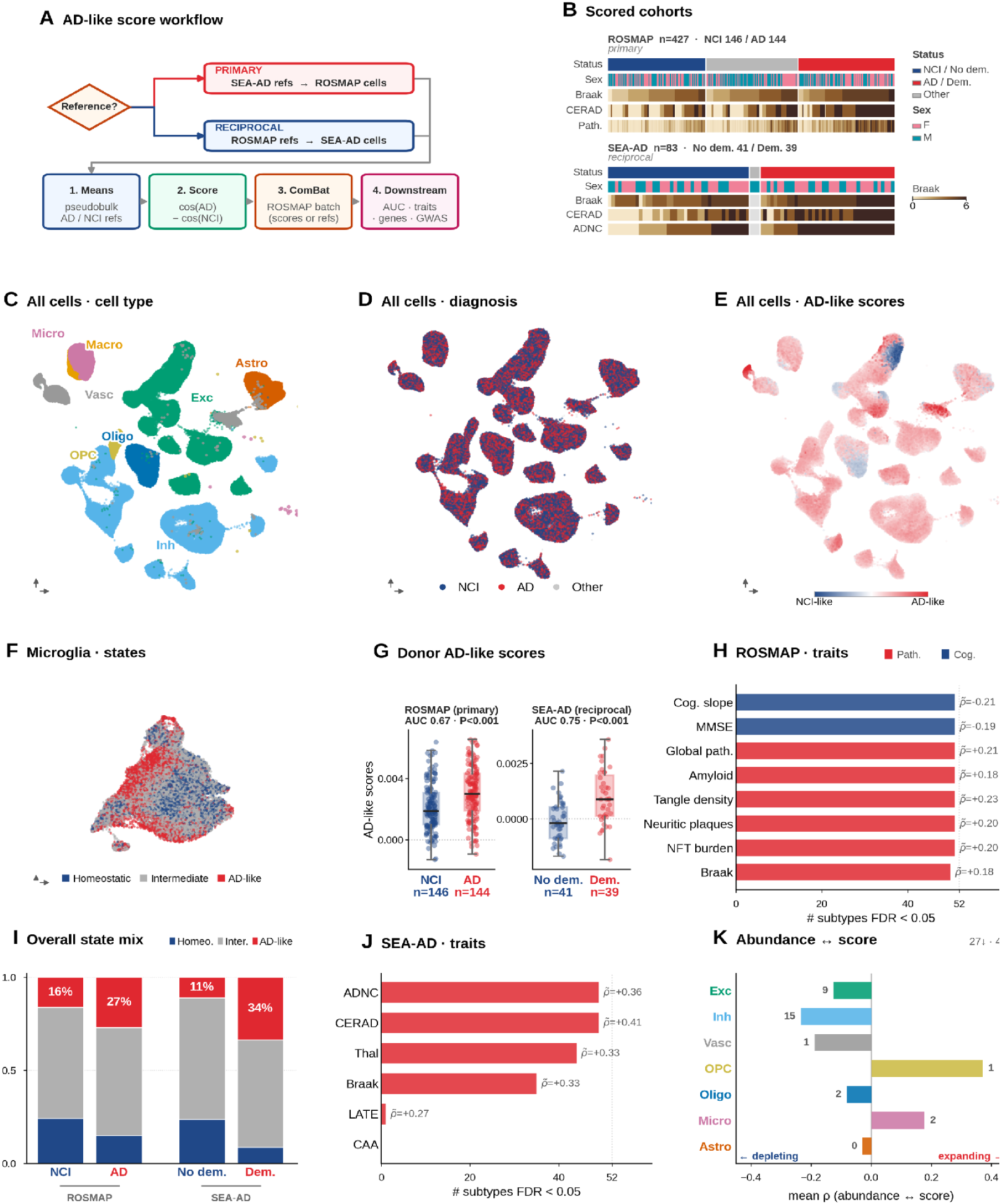
Bidirectional cross-cohort clinical disease-score overview. (A) Workflow: pseudobulk AD / NCI references are built in one cohort (primary: SEA-AD references → ROSMAP cells; reverse: ROSMAP references → SEA-AD cells), each cell is scored as cos(AD) − cos(NCI), ROSMAP batch is removed with ComBat (from the donor scores in the primary direction and from the references in the reverse direction), and downstream AUC, trait, gene and GWAS analyses follow. (B) Donor annotation heatmap for both scored cohorts (ROSMAP n = 427, NCI 146 / AD 144; SEA-AD n = 83, No dementia 41 / Dementia 39): status, sex, Braak, CERAD and pathology/ADNC. (C–E) Harmony UMAP of all ROSMAP cell types (5,000 cells per subtype) colored by major cell type, diagnosis and AD-like score. (F) Microglia UMAP with score-defined homeostatic / intermediate / AD-like states. (G) Donor-level global AD-like scores in ROSMAP (NCI vs AD; AUC 0.669) and SEA-AD (No dementia vs Dementia; AUC 0.750). (H) Number of ROSMAP subtypes (of 52) with FDR < 0.05 Spearman associations to curated pathology (red) and cognition (blue) traits, annotated with median significant ρ. (I) Overall state mix in control versus case donors of both cohorts. (J) Number of SEA-AD subtypes with FDR < 0.05 Spearman associations to CERAD, ADNC, Braak, Thal, CAA and LATE, annotated with median significant ρ (BH-FDR). (K) Mean Spearman ρ between subtype abundance and AD-like score by major cell type (negative = depleting); numbers give significant subtypes. Per-cell scores in E, F and I are batch-corrected (ROSMAP: each cell shifted by its donor’s ComBat correction; SEA-AD: scored against batch-corrected ROSMAP references).

To determine whether this separation depends on the cohort used to define disease, we reversed the design. ROSMAP AD dementia (cogdx 4) and NCI (cogdx 1) pseudobulk references scored every SEA-AD cell, again at the 52 shared CellTypist subtypes, with ComBat batch correction applied to reference construction (Table S1). In SEA-AD, the mean per-subtype AUC was 0.73 and 50 of 52 subtypes were significant at FDR < 0.05, with a global AUC of 0.75 (Figure 1G).

Harmony UMAPs of all ROSMAP cells colored by major cell type, diagnosis and AD-like score show that the score varies between cell-type clusters, while cells from AD and NCI donors are intermixed throughout the atlas (Figure 1C–E). Within microglia, AD-like cells were concentrated in one region of the UMAP (Figure 1F), and the AD-like fraction of microglia was higher in AD dementia than in NCI donors (25% vs 16%; Figure 3). The same shift toward AD-like states was present across both cohorts at the whole-dataset level (Figure 1I). Donors with higher scores also tended to have fewer cells of a given subtype: of the 31 subtypes with a significant abundance–score correlation, 27 were negative and only 4 positive, concentrated in excitatory and inhibitory neurons (Figure 1K).

To assess whether the disease score reflects measures of disease severity that were not used to build the references, we examined its associations with neuropathology and cognition. In ROSMAP, the per-subtype score was broadly associated with curated pathology and cognition traits, led by tangle density and neurofibrillary tangle burden (ρ ≈ +0.23 and +0.20) and global pathology (ρ ≈ +0.21), with cognitive slope and MMSE negatively associated (ρ ≈ −0.21 and −0.19; Figure 1H). Consistent with this, in SEA-AD, the per-subtype score was broadly associated with CERAD, ADNC, Braak and Thal staging (Figure 1J).

### Cosine-Similarity single-cell Alzheimer’s disease score discriminates AD dementia from no impairment

To identify which cell populations carry the strongest disease association, we compared batch-corrected donor-level scores between clinical groups within each subtype. The score was calculated per cell as the difference in cosine similarity to the AD and NCI reference vectors, then averaged within each donor and subtype.

In ROSMAP, the median global donor disease score was 3.00×10⁻³ in AD dementia and 1.87×10⁻³ in NCI (AUC 0.67, Mann-Whitney p = 6.66×10⁻⁷; Figure 1G). Donors with AD dementia scored higher than cognitively unimpaired donors in all 52 subtypes (AUC > 0.5; mean AUC 0.64; range 0.53–0.69), and their median score was higher in 52 of 52. Fifty subtypes reached AUC > 0.60, and the effect size was moderate overall (median Cohen’s d = 0.51; range 0.10–0.67; Figure 2A,B). Discrimination was significant in 51 of 52 subtypes (FDR < 0.05), including 18 of 19 excitatory (mean AUC 0.65), all 3 oligodendrocyte (0.64), all 3 immune (0.65), the single OPC (0.62), 4 of 4 astrocyte (0.66), 2 of 2 vascular (0.60) and 20 of 20 inhibitory subtypes (0.64). Several glial and immune subtypes showed comparable discrimination, including Oligo_MOG_OPALIN (0.63), Macro_F13A1_COLEC12 (0.65), Astro_AQP4_SLC1A2 (0.65) and the microglial subtypes Micro_P2RY12_APBB1IP and Micro_P2RY12_GLDN (0.66 and 0.65).

**Figure 2.**
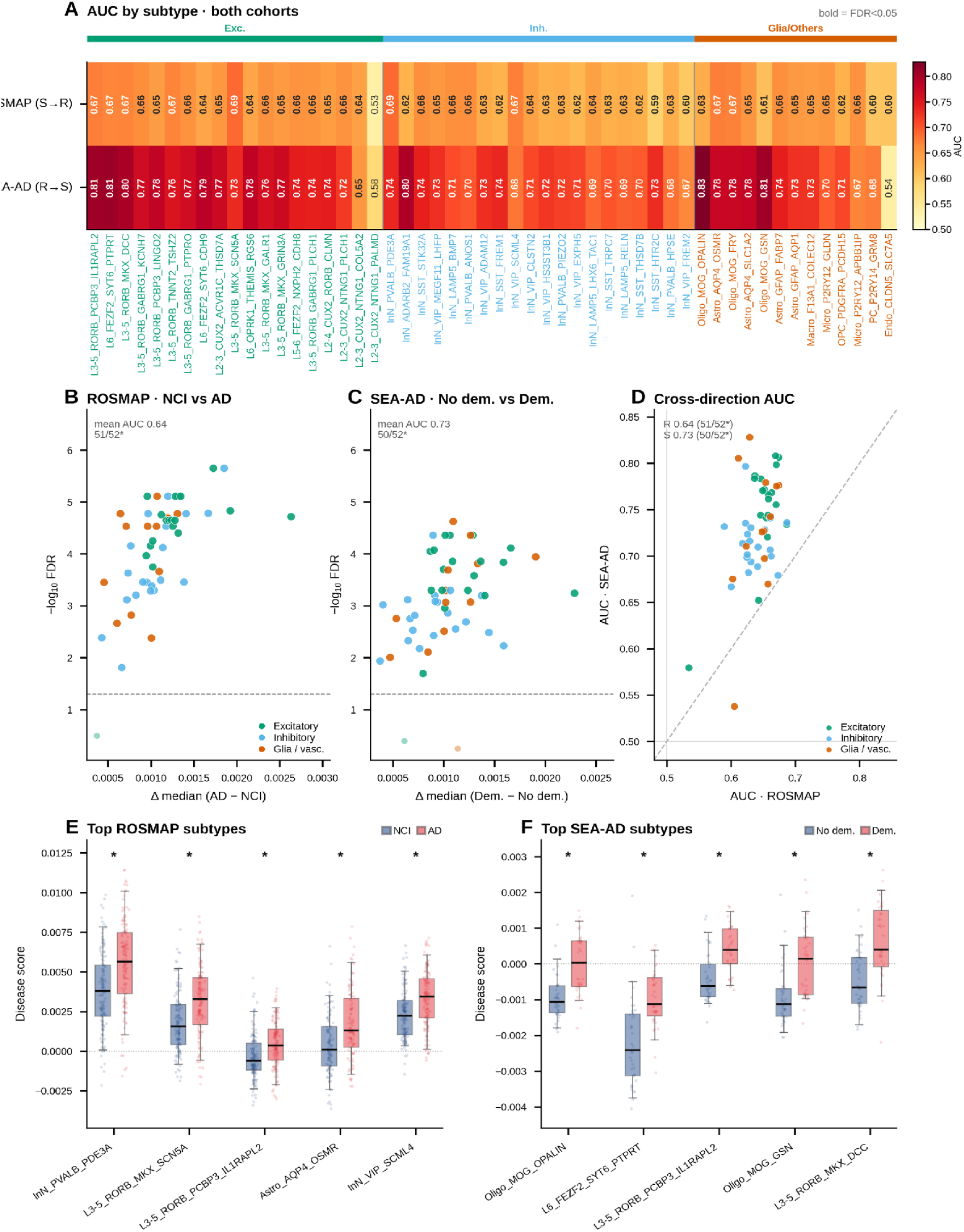
Clinical discrimination by the disease score in both directions. Batch-corrected donor-level scores. (A) Per-subtype AUC heatmap for ROSMAP cells scored by SEA-AD references (S→R; NCI vs AD) and SEA-AD cells scored by ROSMAP references (R→S; No dementia vs Dementia); bold, FDR < 0.05. (B, C) Per-subtype volcano plots (Δ median case − control vs −log₁₀ FDR) for ROSMAP (B; mean AUC 0.64, 51/52 significant) and SEA-AD (C; mean AUC 0.73, 50/52 significant); dashed line, FDR = 0.05; pale points, FDR ≥ 0.05. (D) Cross-direction AUC per subtype (ROSMAP x, SEA-AD y; dashed line, identity); inset, mean AUC and number of significant subtypes (R, ROSMAP; S, SEA-AD). (E, F) Donor score distributions for the five subtypes with the highest AUC in ROSMAP (E) and SEA-AD (F); * BH-FDR < 0.05.

**Figure 3.**
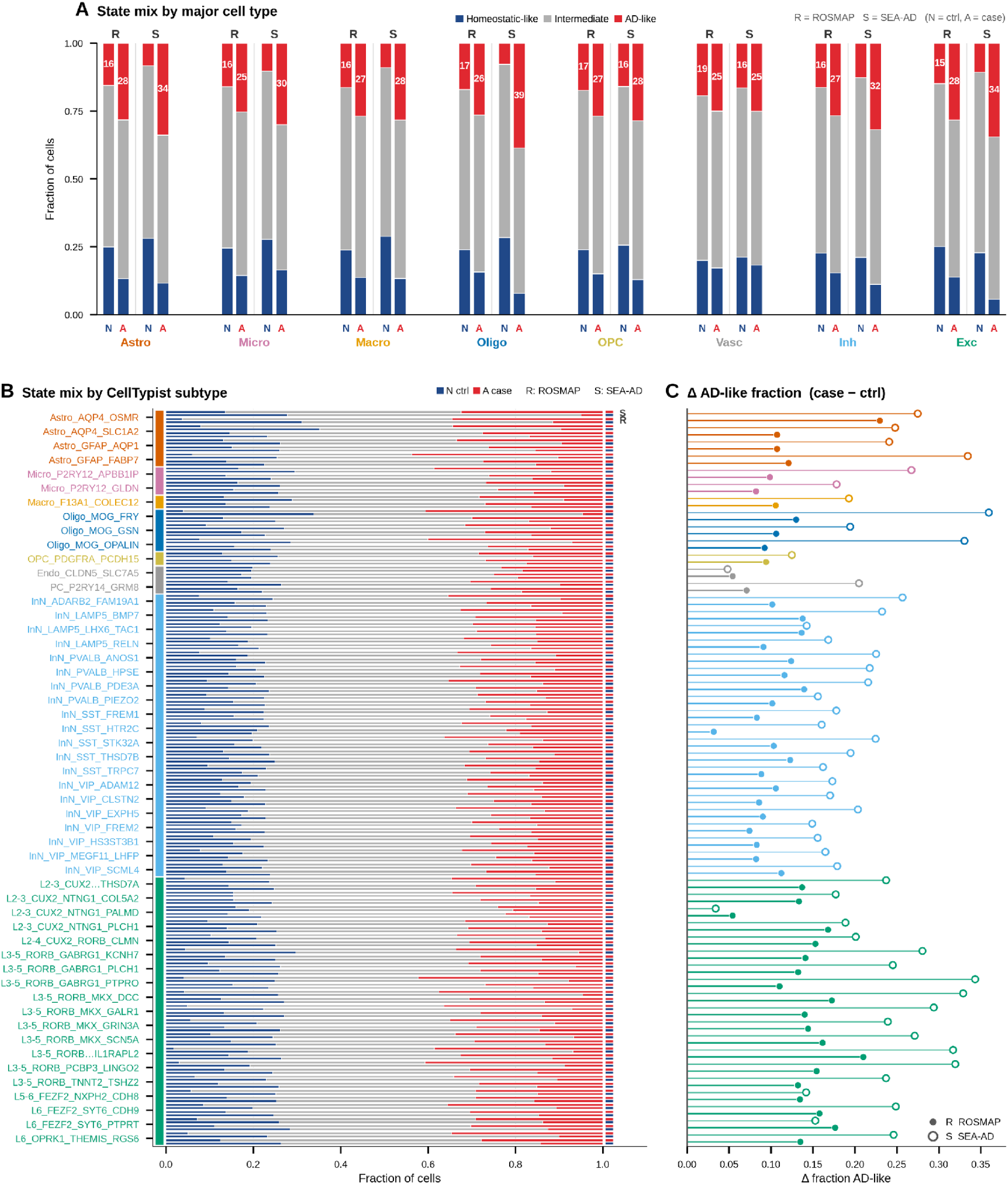
Score-defined cell states in both cohorts. States are within-subtype quintiles of the clinical score (≤ 20th percentile, homeostatic-like; ≥ 80th, AD-like; otherwise intermediate). R, ROSMAP (SEA-AD→ROSMAP scores; N = cogdx 1, A = cogdx 4); S, SEA-AD (ROSMAP→SEA-AD scores; N = No dementia, A = Dementia); all cells, batch-corrected per-cell scores. (A) State mix by major cell type (numbers, % AD-like). (B) State mix for all 52 CellTypist subtypes. (C) Difference in AD-like fraction (case − control) per subtype; filled, ROSMAP; open, SEA-AD.

We next examined whether these patterns held when ROSMAP references scored SEA-AD cells. Discrimination was stronger in this direction, with a global donor AUC of 0.75 (41 No dementia vs 39 Dementia; p = 1.23×10⁻⁴; Figure 1G) and a mean per-subtype AUC of 0.73 (median Cohen’s d = 0.89; range 0.24–1.31). In total, 50 of 52 subtypes were significant at FDR < 0.05 and 50 exceeded AUC 0.60 (Figure 2A,C). Significant subtypes included all 20 inhibitory (mean AUC 0.71), 18 of 19 excitatory (0.75), all oligodendrocyte (0.80), astrocyte (0.76) and immune (0.70) subtypes and the OPC subtype (0.71). The highest-ranking subtypes included Oligo_MOG_OPALIN, L6_FEZF2_SYT6_PTPRT, L3-5_RORB_PCBP3_IL1RAPL2, Oligo_MOG_GSN and L3-5_RORB_MKX_DCC (Figure 2F).

Subtype AUCs were moderately concordant between the two directions (Spearman ρ = 0.36, p = 9.37×10⁻³), and 51 of 52 subtypes discriminated better when SEA-AD cells were scored (Figure 2D). Per-subtype values are listed in Supplementary Table S2. Together, these results show that the dementia-associated signal is present across cell classes but varies in strength, with *RORB*⁺ and *FEZF2*⁺ excitatory neurons among the strongest in both cohorts.

### Disease-associated cell states expand in nearly every subtype in both cohorts

To characterize how the disease score distributes within each subtype, cells were assigned to homeostatic-like, intermediate, or AD-like states based on within-subtype score quintiles. The AD-like fraction rose from 16% of cells in NCI donors to 27% in AD dementia donors in ROSMAP, and from 11% to 34% between No-dementia and Dementia donors in SEA-AD, with a matching loss of homeostatic-like cells (Figure 1I; Figure 3A). This shift was present in every major cell type, in 52 of 52 subtypes in ROSMAP and in all 52 subtypes in SEA-AD (Figure 3B), and was larger in SEA-AD for almost all subtypes (Figure 3C). Thus, the donor-level difference in score reflects a change in the balance of cell states across cell populations, with AD-like cells present in both clinical groups but in a higher proportion in donors with AD.

### The single-cell Alzheimer’s disease score increases across graded clinical and neuropathological severity in both cohorts

To determine whether the score reflects graded disease severity beyond the two-group contrast, we first compared ROSMAP scores across all six clinical diagnosis levels. The references came from SEA-AD, so no ROSMAP donor, including those with intermediate or mixed diagnoses (cogdx 2, 3, 5 and 6), contributed to them. Across NCI (n = 146), MCI without other cause (n = 102), MCI with other cause (n = 8), AD without other cause (n = 144), AD with other cause (n = 16) and other dementia (n = 11), the global batch-corrected disease score increased with cogdx level (Spearman ρ = 0.22, p = 5.3×10⁻⁶; Kruskal-Wallis p = 1.8×10⁻⁵; Supplementary Figure S4A). Donors with MCI without other cause lay between NCI and AD dementia (median 0.21×10⁻² vs 0.19×10⁻² and 0.30×10⁻²). The correlation was positive in 52 of 52 subtypes (median ρ = 0.19) and strongest in L3-5_RORB_MKX_SCN5A (ρ = 0.25), followed by Astro_GFAP_FABP7, Astro_AQP4_OSMR, Oligo_MOG_FRY and other RORB⁺ excitatory subtypes.

We next asked whether the same gradient appears across neuropathological stages, which are assessed independently of clinical diagnosis. Across Braak stages 0 to 6 (n = 7, 42, 65, 105, 94, 105 and 9 donors), the global score correlated with stage (ρ = 0.21, p = 9.0×10⁻⁶; Kruskal-Wallis p = 5.1×10⁻⁶; Supplementary Figure S5A).

To test whether graded associations also arise in the reverse direction, we examined SEA-AD cells scored with ROSMAP references. The global score was lowest in the three Reference donors, intermediate in No-dementia donors and highest in Dementia donors (AUC 0.75, p = 1.2×10⁻⁴; Figure 4A; Supplementary Figure S4B). It increased from Not AD through Low and Intermediate to High AD neuropathologic change (ρ = 0.39, Kruskal-Wallis p = 5.5×10⁻³, excluding Reference donors; Figure 4B; Supplementary Figure S6B) and strongly separated the nine severely affected donors from the remaining 71 (AUC 0.95, ρ = 0.50, p = 1.1×10⁻⁵; Figure 4C). Within subtypes, the score was associated with cognitive status in 50 of 52 subtypes (median significant ρ = 0.41), ADNC in 49 (0.36) and severely affected status in 51 (0.46). Among other pathology measures, the score was associated with CERAD score in 49 subtypes and with Braak stage and Thal phase in 35 and 44, but with cerebral amyloid angiopathy and LATE-NC in only 0 and 1 subtypes (Figure 1J; Supplementary Figure S5B).

**Figure 4.**
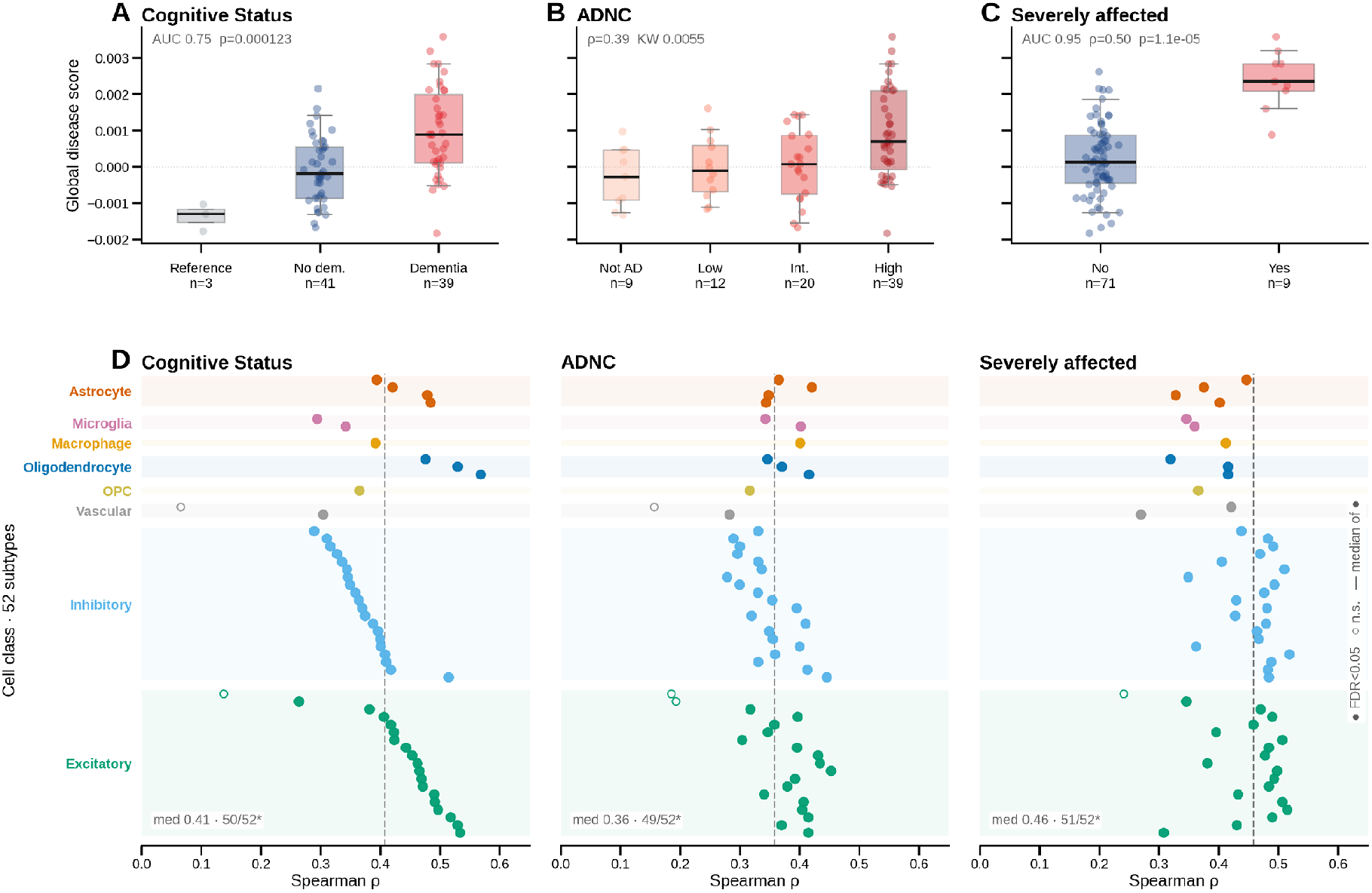
The ROSMAP→SEA-AD clinical disease score tracks SEA-AD severity axes. (A–C) Donor-level global disease score by (A) Cognitive Status (Reference, No dementia, Dementia; AUC and Mann–Whitney p for No dementia vs Dementia), (B) ADNC (Not AD, Low, Intermediate, High; Spearman ρ and Kruskal–Wallis p exclude Reference donors) and (C) severely affected donor status (No vs Yes). (D) Per-subtype Spearman ρ between the subtype score and each severity axis for all 52 subtypes, grouped by cell class. Filled dots, FDR < 0.05 (BH-FDR); open dots, not significant; dashed line, median ρ of significant subtypes.

Together, these results show that a score defined from two clinical groups also follows graded severity, and in SEA-AD is associated mainly with AD-type pathology.

### The single-cell Alzheimer’s disease score tracks neuropathology and cognitive decline

The score was defined from clinical diagnosis alone, so we next asked which aspects of Alzheimer’s disease it reflects. We related the batch-corrected score of each subtype to quantitative neuropathology and cognitive measures from ROSMAP donors (Figure 5A,B). Tangle density was significant in 51 of 52 subtypes (median significant ρ = 0.23) and neurofibrillary tangle burden in 51, followed by global AD pathology (51), neuritic plaques (51), Braak stage (50), amyloid load (51) and diffuse plaques (47). The score was also negatively correlated with longitudinal cognitive trajectory: global, episodic and perceptual-orientation decline slopes and last-visit MMSE (45–51 subtypes; median significant ρ ≈ −0.20). Microglia carried the strongest single associations with plaque and tangle burden (e.g. Micro_P2RY12_GLDN vs neuritic plaques ρ = 0.32), while L3-5_RORB_PCBP3_IL1RAPL2 showed the strongest association with last-visit MMSE (ρ = −0.28).

**Figure 5.**
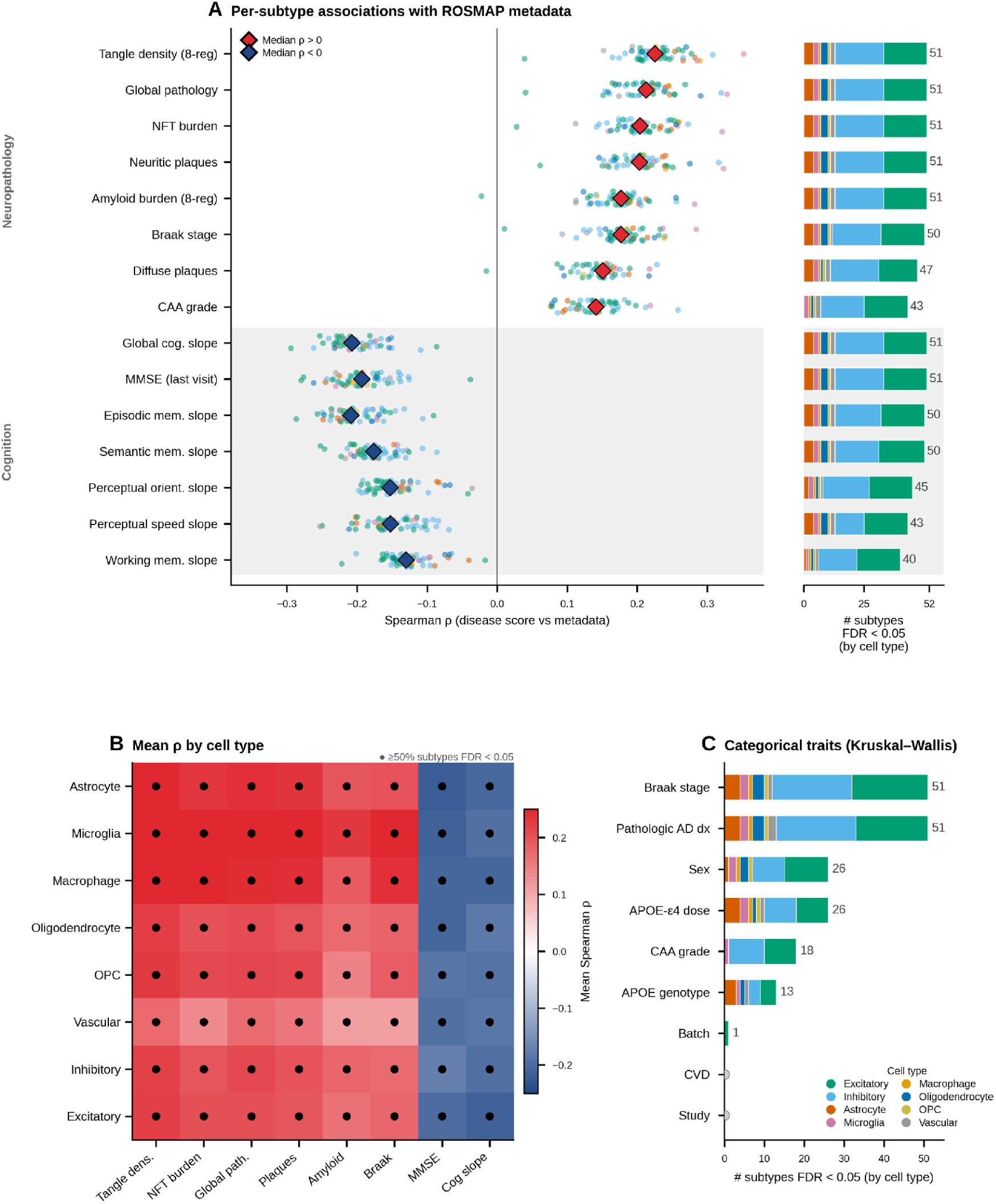
Associations of the disease score with ROSMAP metadata. Batch-corrected SEA-AD→ROSMAP donor scores for each of the 52 subtypes, related to ROSMAP donor traits (427 donors). (A) Spearman ρ between each subtype’s score and each neuropathology and cognition trait; each dot is one subtype, colored by major cell type, and the diamond marks the median ρ across the 52 subtypes. Right, number of subtypes with FDR < 0.05, stacked by major cell type. (B) Mean ρ across the subtypes of each major cell type for selected traits; dots, at least half of that cell type’s subtypes at FDR < 0.05. (C) Number of subtypes with FDR < 0.05 in a Kruskal–Wallis test for categorical traits, stacked by major cell type; sequencing batch and study (ROS vs MAP) are negative controls, and grey markers indicate no significant subtype. FDR, Benjamini–Hochberg across all 1,248 Spearman tests (A, B) or all 624 Kruskal–Wallis tests (C). Clinical diagnosis at death and at the last visit, which overlap the clinical groups used to define the score, were tested but are not shown (see Supplementary Table S3 and Supplementary Figure S2).

*APOE* ε4 dose was associated with the score in 17 of 52 subtypes by Spearman correlation (26 by Kruskal–Wallis; Figure 5C). Sex was associated in 26 of 52 subtypes by Kruskal–Wallis and remains a covariate to consider in downstream use of the score.

The pathology and cognition associations survived adjustment. In per-subtype linear models of the score on each trait plus age at death, sex, postmortem interval and sequencing batch, tangle density remained significant in 52 of 52 subtypes, neurofibrillary tangles in 51, global AD pathology in 51, neuritic plaques and last-visit MMSE in 50 and 51, global and episodic-memory decline slopes in 51 each, Braak stage in 49 and amyloid load in 50 (Supplementary Table S3). These results show that the score reflects both Alzheimer’s disease pathology, particularly tau tangles, and cognitive impairment, with different cell types contributing most strongly to each.

### Genes driving the single-cell Alzheimer’s disease score are mitochondrial and synaptic transcripts

To identify which genes drive the separation, we resolved the cosine-similarity difference into additive per-gene contributions at pseudobulk resolution. This resolution reproduces the per-donor score before batch correction exactly (Spearman ρ ≥ 0.9996 in every subtype). Driver genes were defined per subtype as the smallest set of genes, ranked by absolute contribution, accounting for 80% of the summed absolute contributions to the score difference between AD dementia and NCI donors (Methods); the term is descriptive and does not imply a causal role. Eleven mitochondrially encoded genes (*MT-CYB*, *MT-ND1*, *MT-ND3*, *MT-ND4*, *MT-CO2*, *MT-CO3*, *MT-ATP6* in all 52 subtypes; *MT-ND2* in 51; *MT-CO1*, *MT-ND4L*, *MT-ND5* in 50) were among the selected drivers of virtually every subtype, and in the median subtype eight of the top-ten contributors were mitochondrially encoded (range 1–10 of 10). Discrimination was retained after regressing the score on mitochondrial read fraction within each subtype (mean AUC 0.63; 51 of 52 subtypes FDR < 0.05).

However, driver genes are long (median genomic span 51 vs 12 kb for other genes) and highly expressed, and GWAS-mapped genes are also long (61 vs 26 kb), so this overlap is not independent evidence of genetic risk. Against random nuclear genes matched to the drivers on gene length the enrichment was small (fold 1.04, empirical p = 0.004), and against genes matched on both length and expression it was absent (fold 1.01, p = 0.28; 1 of 52 subtypes FDR < 0.05). AD-associated pathways shared across subtypes were synaptic and neuronal, such as protein–protein interactions at synapses and axonogenesis (Figure 6B,F).

**Figure 6.**
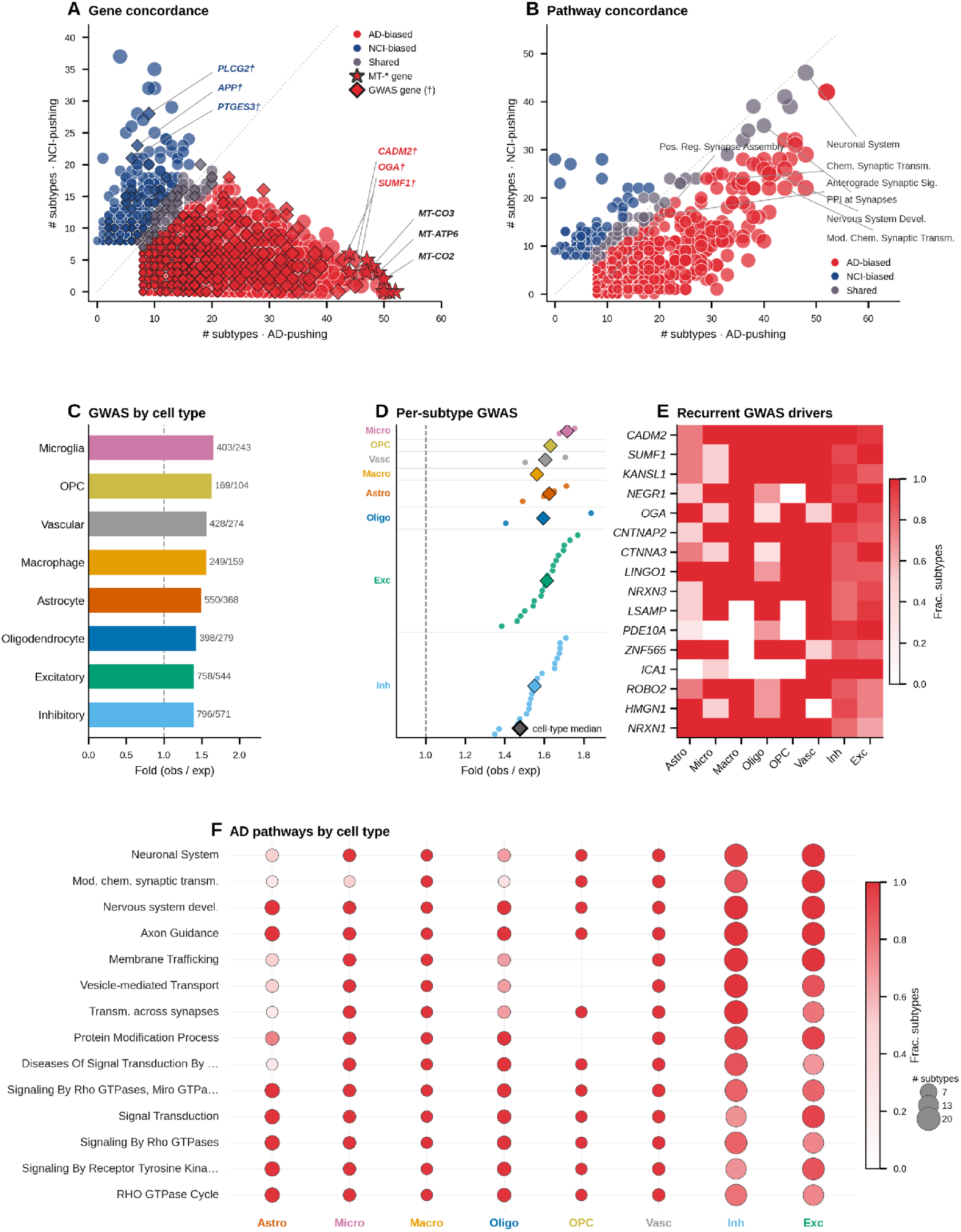
Gene and pathway importance for the clinical SEA-AD→ROSMAP score. Driver genes are the smallest set accounting for 80% of the summed absolute per-gene contributions in each subtype; AD-pushing and NCI-pushing refer to the sign of the contribution. (A) Gene concordance: number of subtypes in which each gene is an AD-pushing (x) or NCI-pushing (y) driver, for genes that are drivers in at least 8 subtypes in one direction; red, AD-biased (x > 1.2 y); blue, NCI-biased (y > 1.2 x); grey, shared; marker size scales with the larger count; ★, mitochondrially encoded genes; ◆ and †, AD GWAS genes. (B) Pathway concordance: number of subtypes in which each Enrichr term (GO Biological Process 2023, KEGG 2021, Reactome 2022 and MSigDB Hallmark 2020; adjusted p < 0.05) is enriched among AD-pushing (x) or NCI-pushing (y) drivers, for terms found in at least 8 subtypes; colours as in A. (C) AD GWAS enrichment for the union of driver genes of each major cell type; labels, observed / expected GWAS genes; dashed line, fold 1. (D) GWAS fold enrichment per subtype; diamonds, cell-type medians. C and D use the unmatched hypergeometric expectation; see text for length- and expression-matched tests. (E) Fraction of each cell type’s subtypes in which the 15 most recurrent GWAS driver genes (plus ties) are drivers. (F) The 14 most recurrent AD-pushing pathways (GO Biological Process 2023 and Reactome 2022, adjusted p < 0.05, significant in at least 10 subtypes; near-duplicate regulation terms merged and off-tissue or disease-database terms removed); colour, fraction of the cell type’s subtypes in which the pathway is enriched; size, number of subtypes.

The gene-level picture was reproduced when the design was reversed. Resolving the ROSMAP→SEA-AD score the same way, the number of subtypes in which each gene was selected as an AD-pushing driver agreed closely between the two directions (Spearman ρ = 0.94 across all 10,425 such genes; 0.89 for the 5,831 genes selected in at least six subtypes in either direction), with all eleven recurrent mitochondrially encoded genes (e.g. *MT-ND1*, *MT-CYB*, *MT-ND2*) among the most recurrent drivers in both (Supplementary Figure S8A,D). Of the 938 AD GWAS genes selected as AD-pushing drivers in either direction, 875 were selected in both, with *CNTNAP2*, *NRXN3* and *CADM2* among the recurrent GWAS drivers (Supplementary Figure S8B,C). Pathway recurrence was likewise concordant (ρ = 0.74 across all 2,789 AD pathways; 0.81 for the 839 pathways significant in at least five subtypes in either direction), led by nervous-system development, axon guidance, membrane trafficking, protein modification and neuronal system (Supplementary Figure S8E). Per subtype, the AD-pushing driver sets of the two directions overlapped with a median Jaccard index of 0.59 for genes and 0.42 for pathways (Supplementary Figure S8F).

### The single-cell Alzheimer’s disease score is negatively correlated with presynaptic proteins

To determine whether the transcriptional score reflects an independent, protein-level readout of synaptic integrity, we compared it with targeted synaptic-protein measurements available for 194 of the 427 ROSMAP donors (Supplementary Table S4). The global batch-corrected score correlated negatively with the presynaptic vesicle-capture composite (zcapture_syn_6; Spearman ρ = −0.25, FDR = 0.004; partial ρ adjusted for age, sex and postmortem interval −0.26), and with SNAP-25, syntaxin-1, VAMP and synaptophysin (ρ = −0.16 to −0.23; all FDR < 0.05). Complexin-1, complexin-2 and the complexin composite showed no association (Supplementary Figure S7B).

At subtype resolution (Figure 7A,B), the negative association was widespread for the vesicle-capture composite (47 of 52 subtypes FDR < 0.05; median ρ = −0.21), VAMP (39), the SNARE composite (32) and SNAP-25 (17). It was absent for all three complexin measures (0). The strongest subtype-level capture-composite correlations spanned cell classes: L2-3_CUX2_NTNG1_PLCH1 (ρ = −0.29), Micro_P2RY12_APBB1IP (−0.28), L2-3_CUX2_NTNG1_COL5A2 (−0.28) and Micro_P2RY12_GLDN (−0.28). The protein-level association is therefore not confined to a single cell type (Supplementary Table S4).

**Figure 7.**
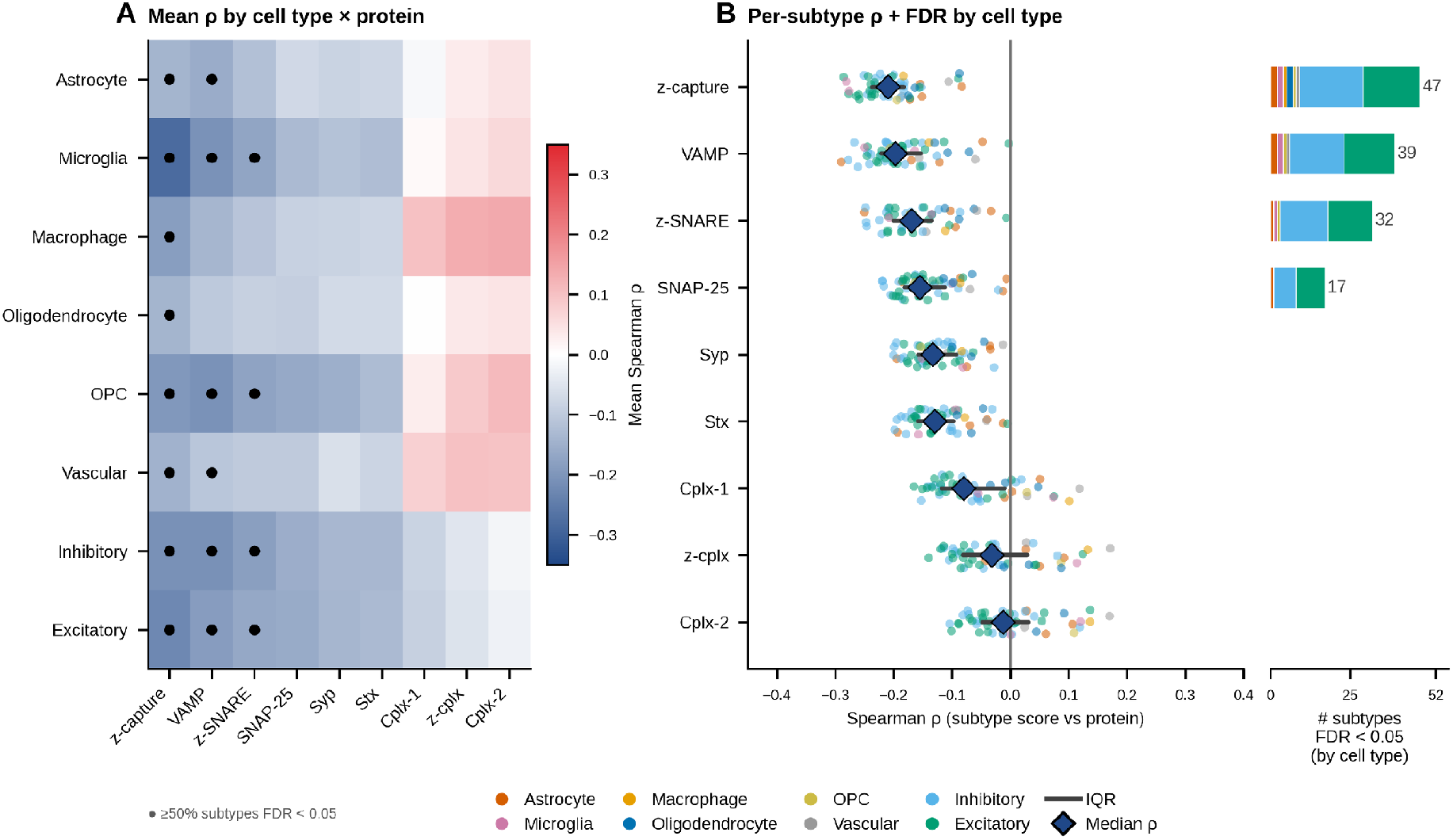
Synaptic-protein associations with the batch-corrected clinical score (SEA-AD→ROSMAP; 194 ROSMAP donors with the targeted presynaptic panel). Measures: z-capture, vesicle-capture composite (zcapture_syn_6); z-SNARE, SNARE-complex composite (zsnare_6); Stx, syntaxin-1; Syp, synaptophysin; Cplx-1 and Cplx-2, complexin-1 and -2; z-cplx, complexin composite (zcomplexin_6). (A) Mean Spearman ρ between subtype donor scores and each measure, averaged over the subtypes of each major cell type; dots, at least half of that cell type’s subtypes at FDR < 0.05. (B) Per-subtype Spearman ρ (dots, coloured by cell type; diamond, median; bar, interquartile range) and, right, number of subtypes with FDR < 0.05 (all negative), stacked by cell type. FDR, BH across the 52 subtypes for each measure. Global (donor-level) correlations are in Supplementary Table S4 and Supplementary Figure S7B.

### The disease score reproduces the AD signature in six bulk-tissue assays

We correlated the per-donor global batch-corrected score with the features of six bulk dorsolateral prefrontal cortex assays available for the same ROSMAP donors: RNA-seq (370 donors), TMT proteomics (147), 450K DNA methylation (348), H3K9ac ChIP-seq (312), miRNA (313) and Metabolon metabolomics (191) (Supplementary Figure S10). The fraction of features at FDR < 0.05 was 87% for RNA-seq, 56% for H3K9ac, 28% for metabolomics, 20% for proteomics, 11% for miRNA and 12% for methylation, and changed by at most 1.3 percentage points after partial adjustment for age, sex and postmortem interval. Canonical neuronal and synaptic transcripts fell with the score (*NEFL* ρ = −0.68, *SNAP25* −0.67, *RAB3A* −0.69, *SYT1* −0.67; FDR < 10⁻³⁰). Proteomics likewise showed loss of VGF and SNAP25 and enrichment of complement and extracellular-matrix programmes among positively correlated proteins. Metabolomics reproduced the established AD brain-metabolome shift (Batra et al., 2023) (branched-chain amino acids and dipeptides up; phosphatidylethanolamines down).

### Cell-type composition does not explain the score

Few subtypes differed in abundance between the groups: in ROSMAP, three SST interneuron subtypes were less abundant in AD dementia (InN_SST_HTR2C, InN_SST_STK32A and InN_SST_TRPC7; Mann–Whitney FDR = 0.02, not significant after adjustment for age, sex, postmortem interval and batch), and in SEA-AD Micro_P2RY12_GLDN and L3-5_RORB_GABRG1_PLCH1 were more abundant in Dementia (FDR < 0.05; Supplementary Table S6). To characterize which subtypes underlie the observed association between the score and cell-type abundance, we analyzed this association at subtype resolution. The score covaried with a subtype’s own abundance in 31 of 52 subtypes (28 consistently within both diagnostic groups), negatively in 27 and positively in 4. In SEA-AD, InN_SST_TRPC7 and InN_LAMP5_RELN showed the same negative association (ρ = −0.54 and −0.61), whereas InN_SST_FREM1 and the OPC did not (Supplementary Figure S11C). This indicates that the score partly reflects cell-type abundance: donors with fewer cells of a given subtype tended to have higher scores for that subtype (Figure 1K). Composition did not, however, account for the difference between the groups: in per-subtype linear models, the number of subtypes with a significant AD effect went from 51 (group only) to 50 after adding the subtype’s own centred log-ratio abundance and 51 after also adding age, sex and postmortem interval in ROSMAP, and from 50 to 50 and 50 in SEA-AD.

### Differential expression identifies few genes separating Alzheimer’s dementia from no cognitive impairment

To compare the score with a conventional case-control approach, we performed pseudobulk differential expression analysis between AD dementia and NCI donors in each subtype (PyDESeq2; 290 ROSMAP donors). At an adjusted p < 0.05 and |log₂ fold change| > 1, no differentially expressed genes were detected in 42 of the 52 subtypes. Each of the remaining 10 subtypes had at most two, for a total of 12 genes (Supplementary Figure S9). Large expression changes in individual genes were therefore rare at the donor level. In contrast, the cosine-similarity score combines contributions across many genes, with 10,598 unique driver genes across subtypes, including recurrent mitochondrially encoded genes. These two gene sets are defined by different criteria, but the comparison indicates that the score potentially captures coordinated, modest expression differences that gene-by-gene thresholds do not detect.

## Discussion

Single-cell studies of Alzheimer’s disease usually give every cell the diagnosis of the donor it came from. Yet cells within one brain differ widely in how affected they are (Fu, Hardy & Duff, 2018). Here we introduce a cosine-similarity transcriptional disease score that gives each cell its own continuous measure of how closely its gene activity resembles disease rather than a cognitively healthy brain. The score compares each cell with disease-positive and disease-negative reference states learned in an entirely independent cohort. Each donor is thus treated as a mixture of cells that look more or less diseased, instead of as uniformly diseased or healthy.

The score generalizes across cohorts. With references built only from SEA-AD clinical diagnoses, the cosine-similarity disease score is able to separate clinical AD dementia from no cognitive impairment in the independent ROSMAP cohort across all 52 cell subtypes. Having no ROSMAP donor contributes to the reference, this is an external validation of the score rather than a within-cohort fit. The score also captures the disease severity. It rises across the six-level clinical diagnosis scale and tracks neuropathology, cognitive decline, synaptic proteins and bulk-tissue signatures. Reversing the design, with ROSMAP references scoring SEA-AD cells, gave larger effects (50 of 52 subtypes; global AUC 0.750) and recovered the same driver genes and pathways. This suggests that the score reflects reproducible biology rather than features of a single cohort.

Effect sizes were moderate (AUC 0.59–0.69 in the significant subtypes) in ROSMAP, and most, but not all, cells from donors with AD dementia received elevated scores. This is expected. A clinical diagnosis is a coarse label for a biological process that advances unevenly across cell types and individuals, and neuropathology and cognitive status are known to correlate only imperfectly, even at the donor level (Nelson et al., 2012). Consistent with a graded signal, MCI donors, who were never used to build the reference, fell between the no-impairment and dementia groups.

Within the scored cohort, the score tracked tau tangle density and neurofibrillary tangles in nearly every subtype. Its negative association with cognitive-decline slopes and last-visit MMSE shows that it carries information about the clinical trajectory, not only about the terminal diagnosis, consistent with a transcriptional state that accumulates progressively alongside tau spread rather than one that switches on only at end-stage disease.

This agrees with independent evidence that RORB-expressing excitatory neurons are selectively vulnerable in AD, accumulating tau pathology and depleting as disease advances (Leng et al., 2021) This is also consistent with the principle that neurodegenerative disease affects specific, often long-range projection neuron populations rather than the cortex uniformly, a pattern attributed to differences in metabolic demand, dendritic complexity and proteostatic burden across neuronal subtypes (Fu, Hardy & Duff, 2018). Microglia show the strongest single associations with plaque and tangle burden, consistent with the literature on glial activation and neuroinflammation in AD (Leng & Edison, 2021). Our score core novelty is the ability to capture two fundamental and complementary aspects of Alzheimer’s disease: neuronal vulnerability changes which best discriminate of the clinical disease state, and glial component that is more tightly coupled to pathology. These findings reflect the two major processes commonly described in models of AD progression: neurodegeneration and neuroinflammation.

At the gene level, mitochondrially encoded transcripts dominate the contributions in nearly every subtype. This observation agrees with the well-established impairment of mitochondrial bioenergetics in AD (Onyango et al., 2016) and with the loss of mitochondrial-translation proteins seen in the bulk proteomics of the same donors (Johnson et al., 2020). These findings are consistent with the mitochondrial cascade hypothesis, which places declining mitochondrial function upstream of amyloid and tau pathology in sporadic, late-onset disease (Swerdlow, Burns & Khan, 2014). Beyond mitochondrial genes, the drivers are enriched for synaptic adhesion and signalling genes such as *NRXN3*, consistent with the role of neurexin-family adhesion molecules in organizing and maintaining synaptic connectivity (Südhof, 2008), and they overlap curated AD GWAS genes, although this overlap is largely explained by the length and high expression of driver genes. The protein-level analysis provides a mechanistic anchor: the transcriptional score is negatively correlated with presynaptic vesicle-capture and SNARE proteins but not with complexins, and it reproduces the neuronal/synaptic loss and immune/complement activation signatures in bulk RNA-seq and proteomics. Together, the gene- and protein-level results point to a disease-associated transcriptional state in which synaptic changes carry the discrimination and are mirrored at the protein level, while mitochondrially encoded transcripts shift in the same direction.

### Strengths and limitations

Several design choices strengthen these conclusions. The reference was built entirely from one cohort and tested in another, so no scored donor contributed to the reference. The result held in both directions, across 52 cell subtypes, and against independent readouts: neuropathology, cognitive trajectory, synaptic proteins and six bulk-tissue assays from the same donors. Differential expression analysis detected no significant marker genes in 42 of 52 subtypes, whereas the disease score gave an AUC above 0.5 in all 52 subtypes (significant in 51) and identified 10,598 driver genes. Building references only from the clear diagnostic extremes, and withholding intermediate diagnoses such as MCI for testing, avoided building diagnostic uncertainty into the score.

Several limitations apply. First, both cohorts are postmortem samples of the aged dorsolateral prefrontal cortex, so the findings are cross-sectional, may not extend to other brain regions, and cannot show whether the transcriptional state precedes or follows pathology. Second, cell types were assigned with a single automated annotation model, and only well-represented subtypes were analyzed, so rare cell types and states may be missed or poorly resolved. Finally, protein measurements were available only for subsets of donors (targeted synaptic proteins, 194 of 427; TMT proteomics, 147), and the score is a research tool rather than a validated diagnostic.

## Conclusion

The cosine-similarity transcriptional score, computed from SEA-AD Dementia and No-dementia pseudobulk reference vectors and applied to an independent cohort, discriminates clinical AD dementia from no cognitive impairment across all 52 fine-grained brain cell subtypes of ROSMAP, significantly in 51 of 52. The score rises across the full clinical diagnosis scale, tracks tau and plaque pathology and cognitive decline, falls with presynaptic protein levels, and reproduces the canonical AD signature in six orthogonal bulk-tissue assays of the same donors. The reverse design, with ROSMAP references scoring SEA-AD, discriminates dementia in 50 of 52 subtypes and tracks ADNC and severe-affected status. Beyond this application to Alzheimer’s dementia, the underlying approach, scoring individual cells by cosine similarity to reference vectors built entirely from one cohort’s clinical labels, is a general method for turning any donor-level clinical or pathological label into a continuous, cell-resolved transcriptional score; external-cohort scoring offers a template for testing whether such scores generalize beyond the cohort that defined them.

## Methods

### Single-cell RNA-seq cohorts

Two independent single-cell RNA-seq (10x Genomics) Alzheimer Disease atlases of the aged human dorsolateral prefrontal cortex were used. ROSMAP (Religious Orders Study and Rush Memory and Aging Project; Bennett et al., 2018) contributed 427 donors and ∼2.66 million raw cells. SEA-AD (Seattle Alzheimer’s Disease Brain Cell Atlas, Brodmann area 9; Gabitto et al., 2024) contributed 84 donors and ∼1.40 million raw cells. After the quality control and annotation steps below, 1,691,315 ROSMAP cells from 427 donors and 533,283 SEA-AD cells from 83 donors were analyzed.

### Cell-type annotation, gene filtering and quality control

Both atlases were annotated with the same CellTypist model (Adult_Human_PrefrontalCortex; Domínguez Conde et al., 2022). Raw counts were library-size normalized to 10,000 counts per cell and log1p-transformed for annotation. Prediction ran in chunks of 25,000 cells with majority voting, and each cell kept its predicted label and maximum class probability. Cells with CellTypist confidence ≤ 0.5 were removed in both cohorts.

Genes were restricted to protein-coding genes (Ensembl REST lookup, biotype protein_coding; ∼18,582 in ROSMAP and ∼18,694 in SEA-AD). The two panels were then intersected, giving 18,468 genes in both cohorts. A subtype was retained if it had more than 5,000 cells in ROSMAP. This gave 52 subtypes, which were applied for both cohorts: 19 excitatory neuron, 20 inhibitory neuron, 4 astrocyte, 3 oligodendrocyte, 1 oligodendrocyte-precursor (OPC), 3 immune (two *P2RY12*⁺ microglial and one *F13A1*⁺ perivascular macrophage) and 2 vascular (endothelial and pericyte) subtypes.

### Clinical ground truth and donor groups

Disease status was defined by clinical diagnosis alone. In ROSMAP, the consensus clinical cognitive diagnosis at death (cogdx) comprises six levels: 1, no cognitive impairment (NCI); 2, mild cognitive impairment (MCI) without another cause; 3, MCI with another cause; 4, Alzheimer’s dementia without another cause; 5, Alzheimer’s dementia with another cause; 6, other dementia. Reference vectors were constructed exclusively from the two diagnostic extremes, cogdx 4 and cogdx 1, as these represent unambiguous disease-positive and disease-negative states; intermediate and mixed-etiology diagnoses were deliberately excluded from reference construction to avoid confounding the reference with diagnostic uncertainty. The binary contrast was accordingly defined as cogdx 4 (AD dementia; n = 144) versus cogdx 1 (NCI; n = 146). The remaining 137 donors (cogdx 2: 102; 3: 8; 5: 16; 6: 11) were withheld from reference construction but scored against it, enabling an independent test of whether the resulting score tracks diagnostic severity in donors unseen during training.

The same principle was applied in SEA-AD, where Cognitive Status defined the contrast: Dementia (n = 39) versus No dementia (n = 41) constitute the two unambiguous classes used to build the reference. Three neurotypical Reference donors, lacking cognitive and neuropathological assessment, could not be assigned to either class; they were scored and displayed in Figure 4A but excluded from all statistical analyses. Additional SEA-AD severity measures, Overall AD Neuropathologic Change (ADNC: Not AD, Low, Intermediate, High; Hyman et al., 2012), Severely Affected Donor status (9 of 80 assessed donors), CERAD score (Mirra et al., 1991), Braak stage (Braak & Braak, 1991), Thal phase, cerebral amyloid angiopathy (CAA), and LATE-NC, served exclusively as orthogonal validation traits.

### Cosine-similarity disease score

Disease association was quantified at single-cell resolution with a four-step cosine-similarity procedure, formalized in Equations 1–4 and applied independently to each ground-truth contrast: (1) raw UMI counts were summed per subject, normalized to 10,000 counts and log1p-transformed (log1p(CP10k)) into a subject-level pseudobulk profile; (2) these profiles were averaged within each disease class to give a class reference vector; (3) each log1p(CP10k)-normalized cell was scored by cosine similarity against the disease-positive and disease-negative references; and (4) the difference between the two similarities gave the per-cell disease score, which was then averaged per subject within each cell type for discrimination analysis.

For each subject s, raw unique molecular identifier (UMI) counts were aggregated across all cells derived from that subject and normalized to 10,000 counts (CP10k) and log1p-transformed to yield a subject-level pseudobulk transcriptional profile:

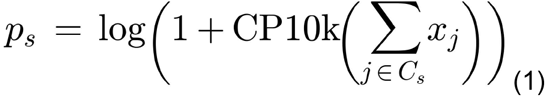

where Cs denotes the set of cells derived from subject s and xj is the raw count vector of cell j. Pseudobulk profiles were computed per subject prior to any aggregation across subjects, never as a flat average over pooled cells, so that subjects contributing disproportionately many cells did not dominate the resulting reference.

For each disease class k (the disease-positive or disease-negative group of the contrast under analysis), a reference transcriptional vector was obtained by averaging pseudobulk profiles across all subjects assigned to that class:

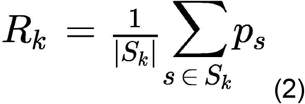

where Sk is the set of subjects assigned to class k. Every individual cell i, itself log1p(CP10k)-normalized, was then scored against each class reference by cosine similarity:

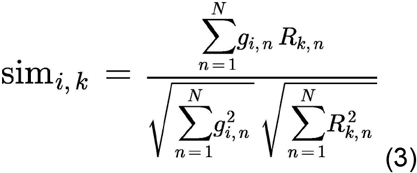

where gi,n and Rk,n denote the expression of gene n in cell i and in reference Rk, respectively, and N = 18,468 is the number of shared genes over which similarity was computed. Cosine similarity was computed using the scikit-learn implementation, which L2-normalizes both vectors internally. A single disease-association score was obtained for each cell as the difference between its similarity to the disease-positive and disease-negative references:

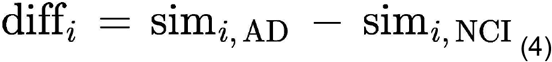

Positive values of diffi indicate that a cell’s transcriptional profile more closely resembles the disease-positive reference; negative values indicate greater resemblance to the disease-negative reference. This score was collapsed to a per-subject mean within each cell type, and discrimination between disease-positive and disease-negative subjects was assessed per cell type using the area under the receiver operating characteristic curve (ROC-AUC), the two-sided Mann-Whitney U test (Benjamini-Hochberg false-discovery-rate corrected across all 52 cell types), and Cohen’s d, defined as the difference in group means divided by the pooled standard deviation.

### Cross-cohort design

In the primary direction, the reference is built using SEA-AD SEA-AD Dementia and No-dementia donorsand applied to score every cell of ROSMAP, analyzed at the resolution of 52 fine-grained CellTypist-derived brain cell subtypes shared between the two cohorts. ROSMAP is the larger scored cohort (427 donors) and carries the richest donor annotation: a six-level consensus clinical diagnosis, quantitative neuropathology, longitudinal cognitive trajectories, a targeted synaptic-protein panel and six bulk-tissue omics assays, which the calculated disease-scores can thus be compared to. We then reverse the design, scoring every SEA-AD cell against ROSMAP AD (Cogdx 4)/ NCI (Cogdx 1) references as reverse external validation (Figures 1 and 2; Table S1). The reference and scored cohorts share no donors, so no leave-one-out procedure was needed. Every result is evaluated against the scored cohort’s own clinical labels.

### Batch correction

To remove the batch effect from ROSMAP, correction was applied on that side of each design. In the primary direction, ROSMAP is the scored cohort, so batch was removed post hoc from the donor-level scores. The (donor, subtype) scores of all 427 ROSMAP donors were arranged as a donor × 52-subtype matrix. Batches with fewer than five donors were pooled into one level, leaving 19 batch levels (18 original batches plus the pooled group). Parametric empirical-Bayes ComBat (Johnson et al., 2007; Wolf et al., 2018) was then fitted with batch as the batch key and the donor’s cogdx value (1-6) as a single continuous covariate.

In the reverse direction, ROSMAP builds the reference, so batch was removed from the reference instead. For each subtype, log1p(CP10k) pseudobulk profiles were built for every ROSMAP donor with both a batch and a cogdx value (∼335–427 donors). ComBat was applied to this donor × gene matrix using the same batch pooling and continuous cogdx covariate. The AD and NCI references were then defined as the means of the corrected cogdx 4 and cogdx 1 donor profiles, and every SEA-AD cell was scored against them.

The effect of correction was quantified in two ways: the fraction of per-subtype score variance explained by batch (η²; mean 8.2% before correction versus 1.3% after, in the primary direction), and a Kruskal–Wallis test of score by batch within each subtype (BH-FDR corrected across 52 subtypes; 16 significant before correction versus 0 after).

### Pseudobulk differential expression analysis

For each CellTypist subtype, raw UMI counts were summed per donor (donors with ≥10 cells of that type) and tested with PyDESeq2 using the design ∼ batch + sex + Study + age at death + PMI + log(number of cells) + clinical diagnosis (AD/NCI).

### Graded severity and metadata association

In ROSMAP, the global and per-subtype batch-corrected scores were related to the six-level cogdx scale, the seven Braak stages, and the four CERAD levels. Each was tested with Spearman correlation against the level rank and with a Kruskal–Wallis test across levels, using all 427 donors.

Five categories of trait associations were evaluated: quantitative neuropathology (global AD pathology; neuritic and diffuse plaque burden; neurofibrillary tangle burden; immunohistochemical amyloid load and PHF-tau tangle density across eight regions; Braak stage, CAA, and cerebrovascular disease); cognition (last-visit clinical diagnosis and MMSE (Folstein et al., 1975), and person-specific slopes of global, episodic, semantic, working-memory, perceptual-speed, and perceptual-orientation decline from linear mixed models, adjusted either for demographics alone or additionally for neuropathology); *APOE* ε4 dose; demographic and technical variables (age at death and at baseline, sex, education, postmortem interval); and the negative controls sequencing batch and study (ROS vs. MAP). Numeric and ordinal traits were tested with Spearman correlation (n ≥ 10 donors); categorical and ordinal traits were tested with Kruskal–Wallis (≥ 2 groups of ≥ 3 donors each). Robustness was assessed with per-subtype OLS models of the form score ∼ trait + age + sex + PMI + C(batch). BH-FDR correction was applied within each results table.

The same framework was applied to SEA-AD donors scored by ROSMAP references, using SEA-AD’s own CERAD, ADNC, Braak, Thal, CAA, LATE-NC, atherosclerosis and arteriolosclerosis staging, age at death and PMI. For Figure 4, the global score was compared across Cognitive Status (AUC and Mann–Whitney U, No dementia vs Dementia), across ADNC levels (Spearman ρ against level rank and Kruskal–Wallis, both excluding Reference donors) and between severely and not severely affected donors (AUC, Mann–Whitney U, Spearman ρ). Per-subtype Spearman correlations with the three severity axes were BH-corrected within the same 520-test family used for the SEA-AD trait associations (52 subtypes × 10 traits; Figure 1J): ADNC is part of that family, and the 52 Cognitive Status and 52 severely affected tests were each corrected together with those 520 tests.

### Integration, UMAP embedding and score-defined cell states

For visualization, 5,000 cells were randomly sampled per ROSMAP subtype (260,000 cells from all 427 donors). Raw counts were normalized to 10,000 per cell and log1p-transformed, and the 2,000 most highly variable genes (Seurat v3) were scaled (maximum value 10) and reduced to 50 principal components. The components were integrated with Harmony (Korsunsky et al., 2019) on batch and donor, and a 30-nearest-neighbour graph on the Harmony components was embedded with UMAP (McInnes et al., 2018).

Cell states were defined within each subtype from quintiles of the per-cell score: ≤ 20th percentile, homeostatic-like; ≥ 80th percentile, AD-like; otherwise intermediate. States were computed on all cells of each subtype in both cohorts, using batch-corrected per-cell scores: in ROSMAP, each cell’s score was shifted by its donor’s ComBat correction for that subtype, so that donor means equal the corrected donor scores; in SEA-AD, cells were scored against the batch-corrected ROSMAP references. Quantiles were computed over all cells of the subtype, from all donors. State fractions were compared between control and case donors (ROSMAP cogdx 1 vs 4; SEA-AD No dementia vs Dementia), requiring at least 20 cells per group. Overall, the analyses included 655,997 NCI and 542,497 AD cells in ROSMAP and 265,800 No-dementia and 230,027 Dementia cells in SEA-AD.

### Per-gene decomposition of the score

To decompose the score into per-gene contributions, we used the fact that cosine similarity L2-normalizes both vectors, so the score of cell i (diff_i, Equation 4) is a dot product, diff_i = x̂_i · (R̂_AD − R̂_NCI), where x̂_i is the L2-normalized log1p(CP10k) profile of cell i and R̂_AD, R̂_NCI are the L2-normalized references. Because the weight vector w = R̂_AD − R̂_NCI is fixed per subtype and direction, gene g contributes w_g · x̂_ig, and these terms sum exactly to diff_i: an algebraic identity, not a fitted model. We defined gene g’s separation contribution as w_g · (x̄_g,AD − x̄_g,NCI), where x̄_g is the donor-weighted mean of x̂_g (averaged over cells within each donor, then over donors). These contributions sum exactly to the difference in mean donor score between the groups. Per-donor sums of w_g · x̄_g reproduced the reported per-donor scores in every subtype (Spearman ρ ≥ 0.9996; mean absolute error < 10⁻⁶). For ROSMAP→SEA-AD, batch correction was applied to the ROSMAP reference vectors at the gene level, so the decomposition is of the batch-corrected score itself. For SEA-AD→ROSMAP, ComBat was applied afterwards to the per-donor scores, so the decomposition shown is of the score before that correction.

For each subtype, driver genes were the smallest set, ranked by |separation contribution|, accounting for 80% of the summed absolute contributions, a descriptive cutoff, not a hypothesis test. Each gene was labeled AD-pushing or NCI-pushing by the sign of its contribution. This driver set was used for all GWAS, Enrichr, and gene-concordance analyses. To test whether mitochondrially encoded genes were required for discrimination, the uncorrected score was recomputed for every ROSMAP cell after removing the 13 mitochondrially encoded genes from both references and cells (each re-normalized), and per-subtype and global discrimination were compared with the full-gene score. Each donor’s mean mitochondrial read fraction was also regressed out of the full-gene score within each subtype, and discrimination was recomputed on the residuals.

### AD GWAS enrichment

AD risk genes were obtained from the NHGRI-EBI GWAS Catalog (Sollis et al., 2023), using genome-wide significant associations (p < 5 × 10⁻⁸) mapped to Alzheimer’s disease and related traits. This yielded 2,086 unique genes, of which 1,308 were present in the 18,468-gene panel. The trait set was broad: 1,352 genes came from case–control or AD-by-proxy (family history) association studies of AD itself, and the remaining 734 only from related analyses, mostly comparisons of AD polygenic-risk-score extremes (425 genes), together with pleiotropy analyses with other traits (for example educational attainment, glucose and lipid levels), age at onset, cognitive decline in AD and cerebrospinal-fluid biomarker levels. For each subtype, enrichment of the driver gene set was tested against the full panel using a one-sided hypergeometric test, with BH-FDR correction applied across the 52 subtypes; a pooled test was additionally performed using the union of driver genes across all subtypes. Both tests were repeated using nuclear genes only, excluding mitochondrially encoded genes from both the driver sets and the background. Because gene length and expression can produce overlap on their own, the pooled nuclear test was repeated against random gene sets matched to the drivers on gene length (genomic span from Ensembl GRCh38 release 104; 20 equal-size bins of log10 length, with 10 and 40 bins as sensitivity analyses), on mean expression (10 bins) and on both (20 × 5 bins), with 5,000 draws each and empirical p = (1 + draws ≥ observed) / (1 + draws). Per-subtype tests were matched on length and on that subtype’s expression (2,000 draws; BH-FDR across the 52 subtypes). A logistic regression of GWAS status on driver status, log10 length and log10 expression was also fitted.

### Pathway analysis

For each subtype, AD-pushing and NCI-pushing driver genes were analyzed separately by Enrichr over-representation (Kuleshov et al., 2016; via GSEApy, Fang et al., 2023). Gene-set libraries were GO Biological Process 2023, KEGG 2021 Human, Reactome 2022 and MSigDB Hallmark 2020. Enrichr was queried through its web service with the default background (all genes annotated in each library) rather than the 18,468-gene panel, so terms shared by genes that are well expressed in brain cells may be favoured. Terms with adjusted p < 0.05 were called significant.

### Cross-direction reproducibility

For every gene, we counted the subtypes in which it was selected as a driver in each direction and compared the two counts by Spearman correlation. The same comparison was made for Enrichr pathways among AD-pushing drivers. For each subtype, we also computed the Jaccard index between the two directions’ AD-pushing driver-gene sets, significant-pathway sets and GWAS-gene subsets.

### Synaptic-protein panel

ROSMAP provides donor-level, z-scored measurements of six targeted presynaptic proteins for 194 of the 427 scored donors: complexin-1, complexin-2, SNAP-25, synaptophysin, syntaxin-1, and VAMP, plus three composites (vesicle capture, zcapture_syn_6; SNARE complex, zsnare_6; complexins, zcomplexin_6). Each measure was correlated with the global batch-corrected score by Spearman correlation and by rank-based partial correlation adjusted for age at death, sex, and PMI, both BH-corrected across the nine measures. Per-subtype Spearman correlations were BH-corrected across the 52 subtypes for each protein. As a robustness check, (donor, subtype) scores based on few cells were removed at thresholds from 1 to 30 cells (retaining 100% to 41% of rows); the capture-composite correlation changed by at most 0.05 (ρ between −0.20 and −0.25) and remained significant at every threshold.

### Bulk multi-omics

We obtained six bulk dorsolateral prefrontal cortex assays from the same ROSMAP donors used for scoring, matched via projid and individualID. The six assays, with processing and donor counts, were: RNA-seq (STAR counts; genes retained at CPM > 1 in ≥ 25% of samples, giving 18,291 genes; log₂(CPM + 1); 370 donors); TMT proteomics (released median-polished, batch-corrected log₂ ratios; 8,817 proteins; 147 donors); Illumina 450K methylation (imputed β-values converted to M-values, log₂(β / (1 − β)), with β clipped to [10⁻⁴, 1 − 10⁻⁴]; 420,132 CpGs; 348 donors); H3K9ac ChIP-seq (read counts across 26,384 acetylation domains, log₂(CPM + 1); 312 donors); NanoString miRNA (released log₂, quantile-normalized; 309 miRNAs; 313 donors); and Metabolon HD4 metabolomics (log₂ of released scaled and imputed values; 1,055 metabolites; 191 donors). For each assay, the per-donor global batch-corrected score was correlated with every feature. These feature-level Spearman correlations were summarised by preranked gene-set enrichment analysis (GSEA; Subramanian et al., 2005; GSEApy, Fang et al., 2023): RNA-seq, proteomic and methylation features were converted to gene symbols (for methylation, the CpG with the largest absolute correlation per gene), ranked by signed ρ and tested against MSigDB Hallmark 2020, GO Biological Process 2023, KEGG 2021 and Reactome 2022 (gene-set sizes 10–500; 1,000 permutations); metabolites were tested in the same way against Metabolon sub-pathways (set sizes 3–200); and H3K9ac domains were compared across annotation classes with Mann–Whitney tests.

### Cell-type composition

For each donor i and subtype k, the cell count n_ik gives the proportion p_ik = n_ik / N_i, where N_i is the donor’s total. Donors with N_i < 200 were excluded. Centered log-ratios were computed with a pseudocount ε = 0.5: clr_ik = log(p_ik + ε) − (1/52) Σ_j log(p_ij + ε). Differential abundance between AD and control donors was tested three ways: Mann–Whitney U on proportions (with log₂ fold change of mean proportions), Welch’s t-test on CLR values, and OLS of CLR on group + age + sex + PMI (+ batch in ROSMAP).

To test whether cell-type composition could account for the disease score itself, we fitted three nested OLS models per subtype: a baseline model relating score to group alone (A: score ∼ group), a model additionally including the subtype’s own CLR-transformed abundance (B: score ∼ group + own-subtype CLR), and a fully adjusted model also including age, sex, and PMI (C: model B + age + sex + PMI). The group coefficient from each model was BH-corrected across subtypes. The relationship between abundance and score was further calculayed by Spearman correlation between p_ik and the donor score, computed across both groups combined, within each group separately, with BH-FDR correction applied across subtypes. A subtype was considered consistently to abundance when the pooled correlation and at least one within-group correlation both reached FDR < 0.05.

### Software and statistical reporting

Analyses were run in Python 3.13 with scanpy, anndata, numpy, pandas, scipy, scikit-learn (Pedregosa et al., 2011), statsmodels, harmonypy, gseapy, matplotlib and seaborn. All tests are two-sided unless stated otherwise (the GWAS hypergeometric test is one-sided). Multiple-testing correction used the Benjamini–Hochberg procedure (Benjamini & Hochberg, 1995) at FDR < 0.05.

## Supplementary Information

Supplementary Figures S1–S11 are appended at the end of this document. They cover the effect of batch correction in both directions (S1), full metadata association matrices for both directions (S2, S3), the disease score across clinical severity, neurofibrillary stage and amyloid-plaque pathology in both cohorts (S4–S6), the full subtype × synaptic-protein association matrix (S7), gene importance for the reverse ROSMAP→SEA-AD score (S8), pseudobulk differential expression (S9), the bulk multi-omics associations (S10) and cell-type abundance versus score (S11). Supplementary Tables S1–S6 follow below.

## Resource availability

### Lead contact

Further information and requests should be directed to Danish Anwer and Annikka Polster.

### Data and code availability

Code to reproduce the cell-type disease score and its cross-cohort discrimination (SEA-AD → ROSMAP and ROSMAP → SEA-AD, including batch correction) is available at https://github.com/Polster-lab/cosine_similarity_disease_score_alzheimer under the MIT license. Primary single-cell atlases are available from the original ROSMAP and SEA-AD releases.

## Acknowledgments

We thank the participants of the Religious Orders Study, Memory and Aging Project and SEA-AD, and the teams that generated and released these atlases. This study was supported by a starting grant from the Chalmers Area of Advance Health Engineering to AP, and a Michael J. Fox Foundation grant to HLN and NPM (MJFF-022355). This work was partially supported by the Research Council of Norway through its Centres of Excellence scheme, project number 332713. The data handling was enabled by resources provided by the National Academic Infrastructure for Supercomputing in Sweden (NAISS), partially funded by the Swedish Research Council through grant agreement no. 2022-06725.

## Author contributions

D.A. designed and implemented the disease-score analyses, generated figures and drafted the manuscript. N.P.M., V.P.W., M.R., T.W.-C. and H.L.N. contributed to interpretation and manuscript revision. A.P. supervised the study and co-wrote the manuscript.

## Supplementary Figures

**Supplementary Figure S1.**
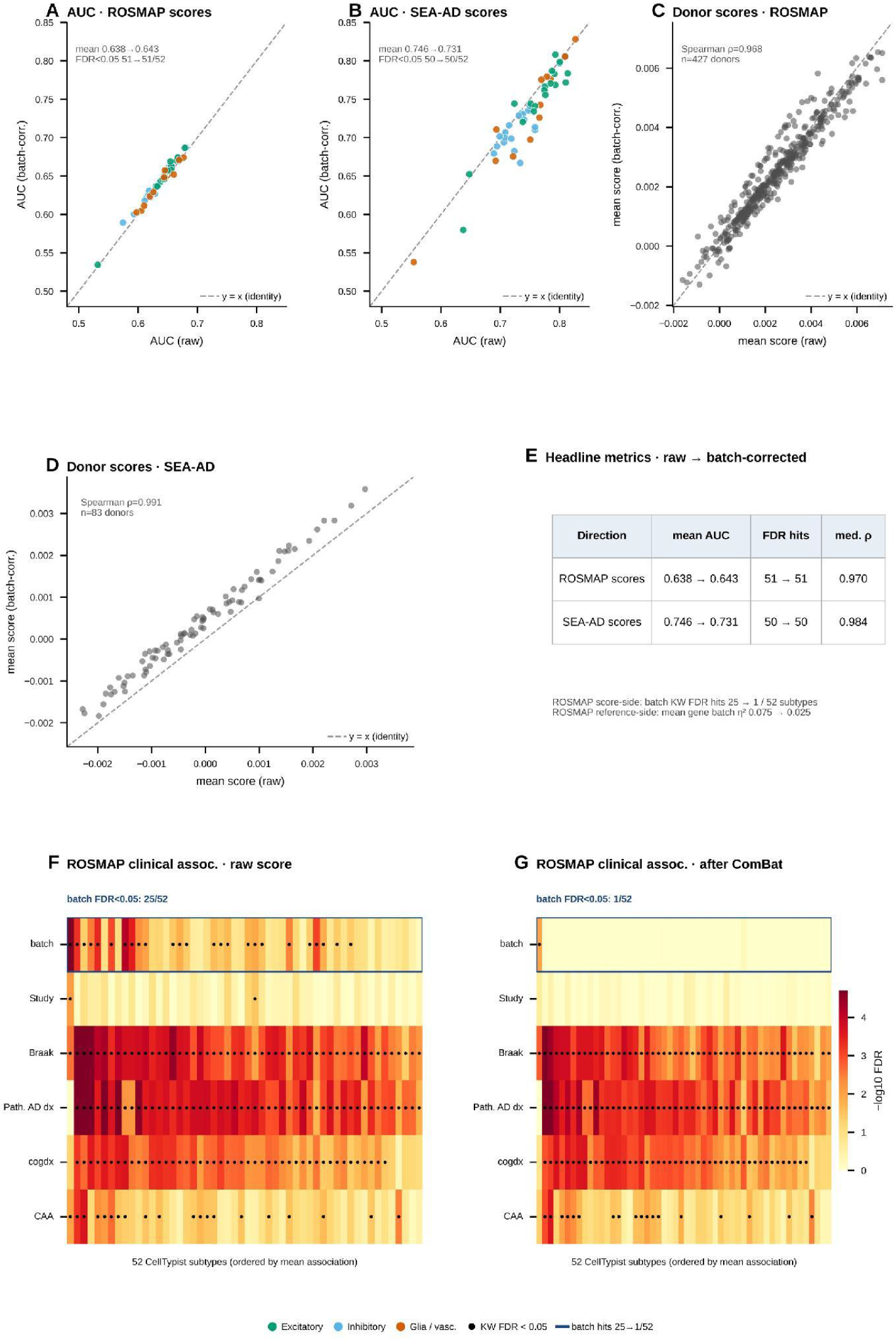
Effect of ComBat batch correction on the clinical disease score in both directions. (A, B) Per-subtype AUC before (x) and after (y) correction for ROSMAP donors scored by SEA-AD references (A; mean 0.638 → 0.643, FDR < 0.05 in 51 → 51 of 52) and SEA-AD donors scored by ROSMAP references (B; 0.746 → 0.731, 50 → 50 of 52); points colored by class; dashed line, identity. (C, D) Donor-level mean score before vs after correction in ROSMAP (C; n = 427, Spearman ρ = 0.97) and SEA-AD (D; n = 83, ρ = 0.99). (E) Headline metrics. Score-side correction removes the batch association in ROSMAP (Kruskal–Wallis FDR < 0.05 in 16 → 0 of 52 subtypes); reference-side correction lowers mean gene-level batch η² from 0.075 to 0.025. (F, G) −log₁₀ FDR of Kruskal–Wallis association of the ROSMAP score with batch, study and clinical/pathological traits before (F) and after (G) correction; dots, FDR < 0.05; subtypes ordered by mean association.

**Supplementary Figure S2.**
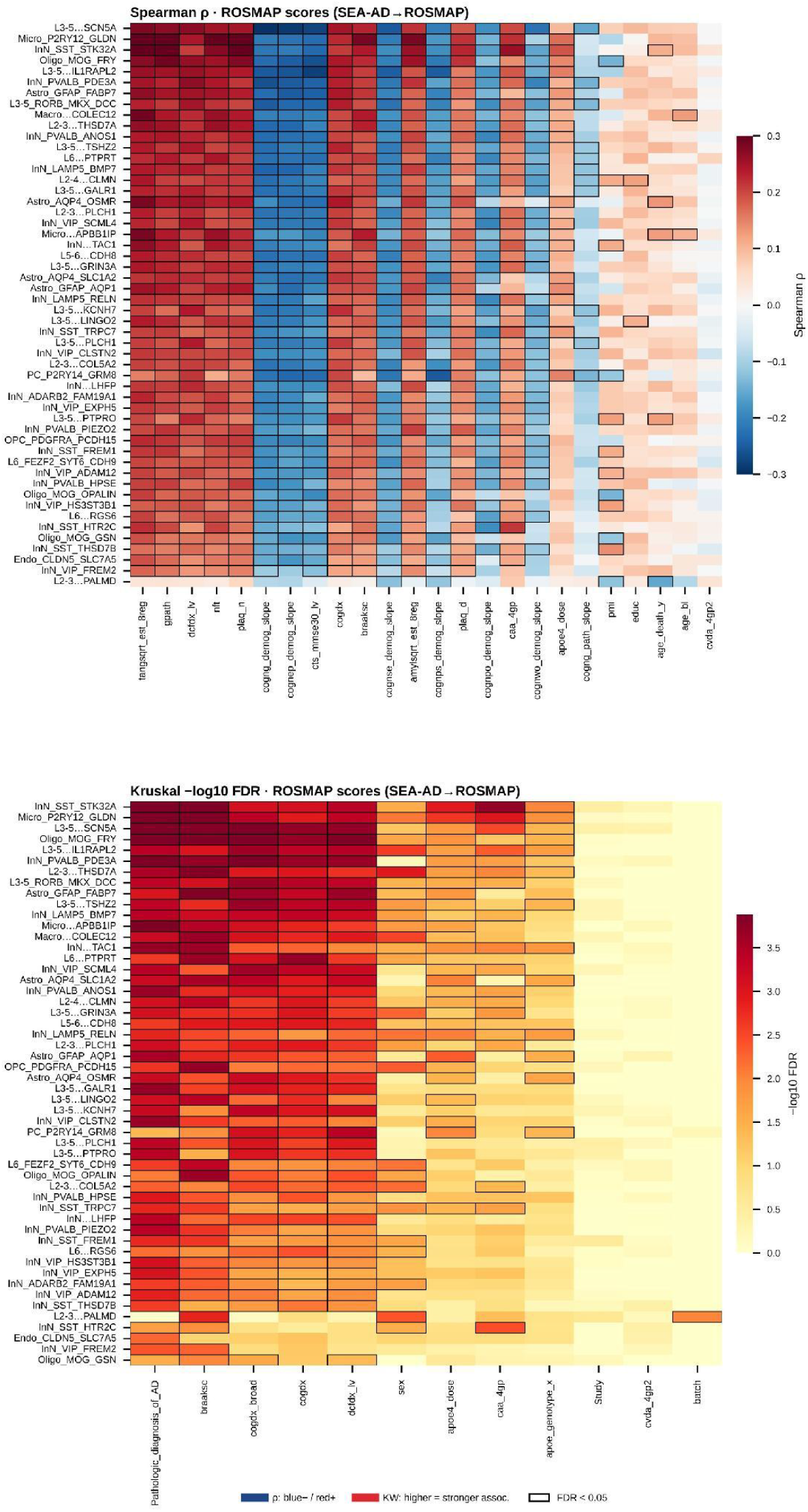
Full metadata association matrix for the batch-corrected SEA-AD → ROSMAP score (all 427 ROSMAP donors). Top, Spearman ρ between each subtype’s donor score (rows) and continuous or ordinal traits (columns: tangle density, global pathology, neurofibrillary tangles, neuritic plaques, Braak, last-visit diagnosis, cognitive-decline slopes, last-visit MMSE, cogdx, amyloid load, CAA, diffuse plaques, *APOE* ε4 dose, PMI, education, pathology-adjusted global slope, age and cerebrovascular disease). Bottom, Kruskal–Wallis −log₁₀ FDR for categorical traits, including batch and study as negative controls. Boxed cells, BH-FDR < 0.05 within each table. Summary counts are in Supplementary Table S2.

**Supplementary Figure S3.**
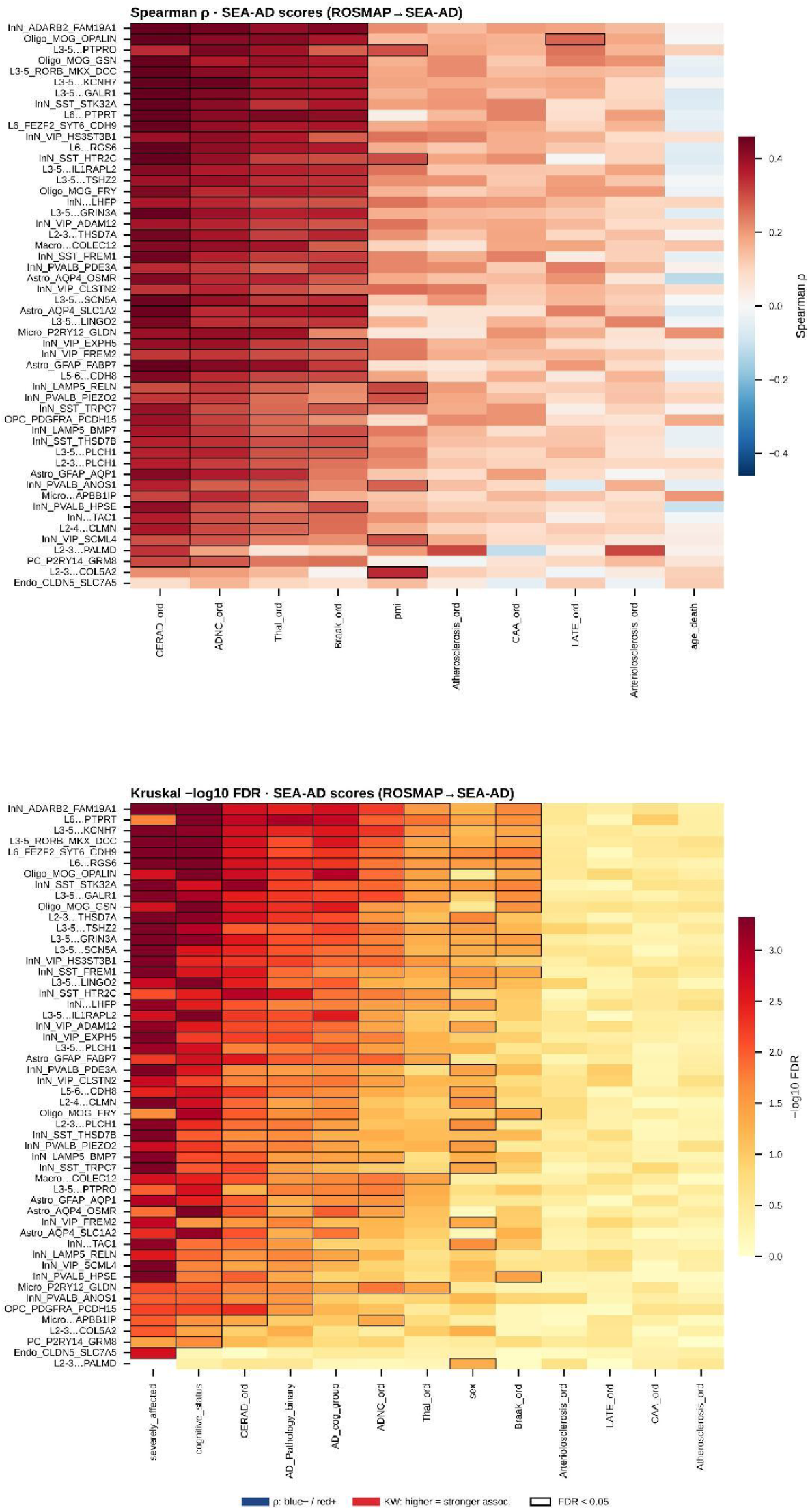
Full metadata association matrix for the batch-corrected ROSMAP → SEA-AD score (SEA-AD donors). Top, Spearman ρ with CERAD, ADNC, Braak, Thal, CAA, PMI, arteriolosclerosis, atherosclerosis, LATE-NC and age at death. Bottom, Kruskal–Wallis −log₁₀ FDR for severely affected status, cognitive status, CERAD, AD pathology (binary), combined ADNC × cognition group, ADNC, Braak, Thal, sex and the vascular / LATE stagings. Boxed cells, BH-FDR < 0.05 within each table. AD-type pathology is associated in most subtypes, whereas vascular pathology and LATE-NC are essentially null.

**Supplementary Figure S4.**
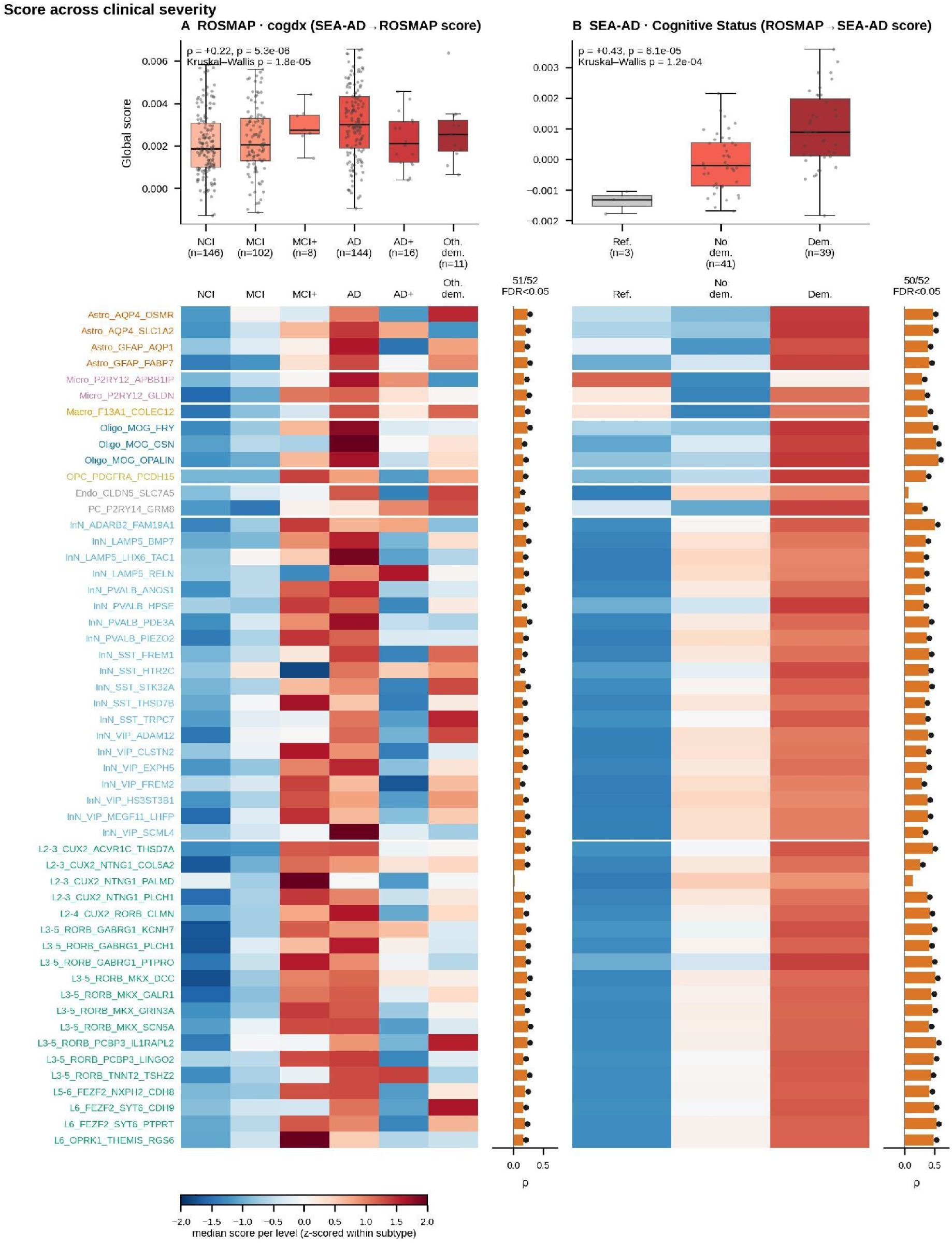
Disease score across clinical severity in both cohorts. (A) ROSMAP, six-level clinical diagnosis at death (cogdx): NCI; MCI, mild cognitive impairment without another cause; MCI+, MCI with another cause; AD, AD dementia without another cause; AD+, AD dementia with another cause; Oth. dem., other dementia. Only cogdx 1 and 4 define the discrimination groups. (B) SEA-AD, Cognitive Status (Ref., Reference; No dem., no dementia; Dem., dementia). Top, global donor score (mean over subtypes) per level, with Spearman ρ against level rank and Kruskal–Wallis p. Bottom, median donor score per level for each of the 52 subtypes, z-scored within subtype (subtype names coloured by major cell type); right, per-subtype Spearman ρ against level rank; ●, BH-FDR < 0.05 across the 52 subtypes. SEA-AD Reference donors are shown but excluded from ρ and Kruskal–Wallis. Batch-corrected clinical scores: ROSMAP scored by SEA-AD references, SEA-AD scored by ROSMAP references.

**Supplementary Figure S5.**
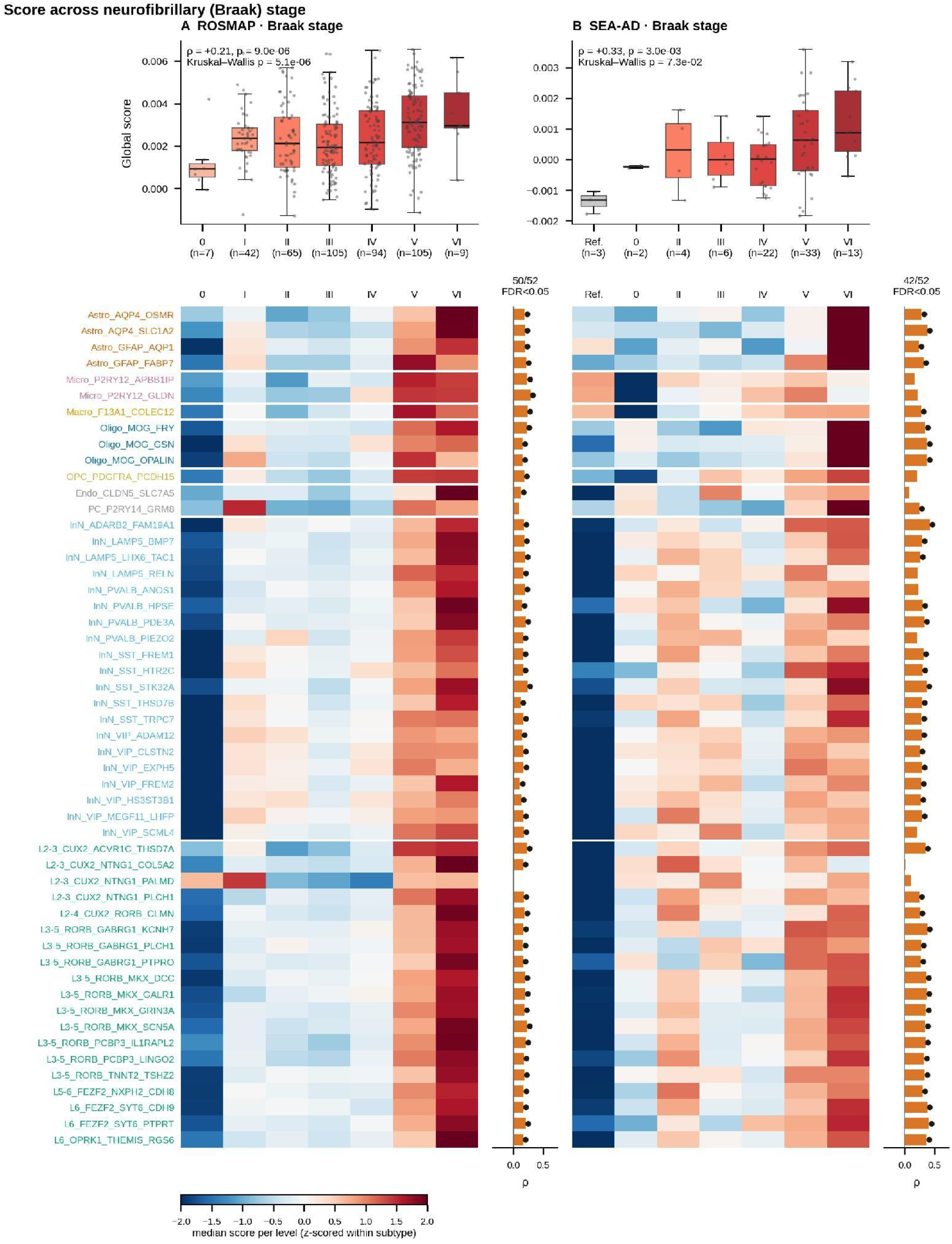
Disease score across neurofibrillary (Braak) stage in both cohorts. (A) ROSMAP, Braak 0–VI. (B) SEA-AD, Braak 0–VI (no donor at stage I). Top, global donor score (mean over subtypes) per level, with Spearman ρ against level rank and Kruskal–Wallis p. Bottom, median donor score per level for each of the 52 subtypes, z-scored within subtype (subtype names coloured by major cell type); right, per-subtype Spearman ρ against level rank; ●, BH-FDR < 0.05 across the 52 subtypes. SEA-AD Reference donors are shown but excluded from ρ and Kruskal–Wallis. Batch-corrected clinical scores: ROSMAP scored by SEA-AD references, SEA-AD scored by ROSMAP references.

**Supplementary Figure S6.**
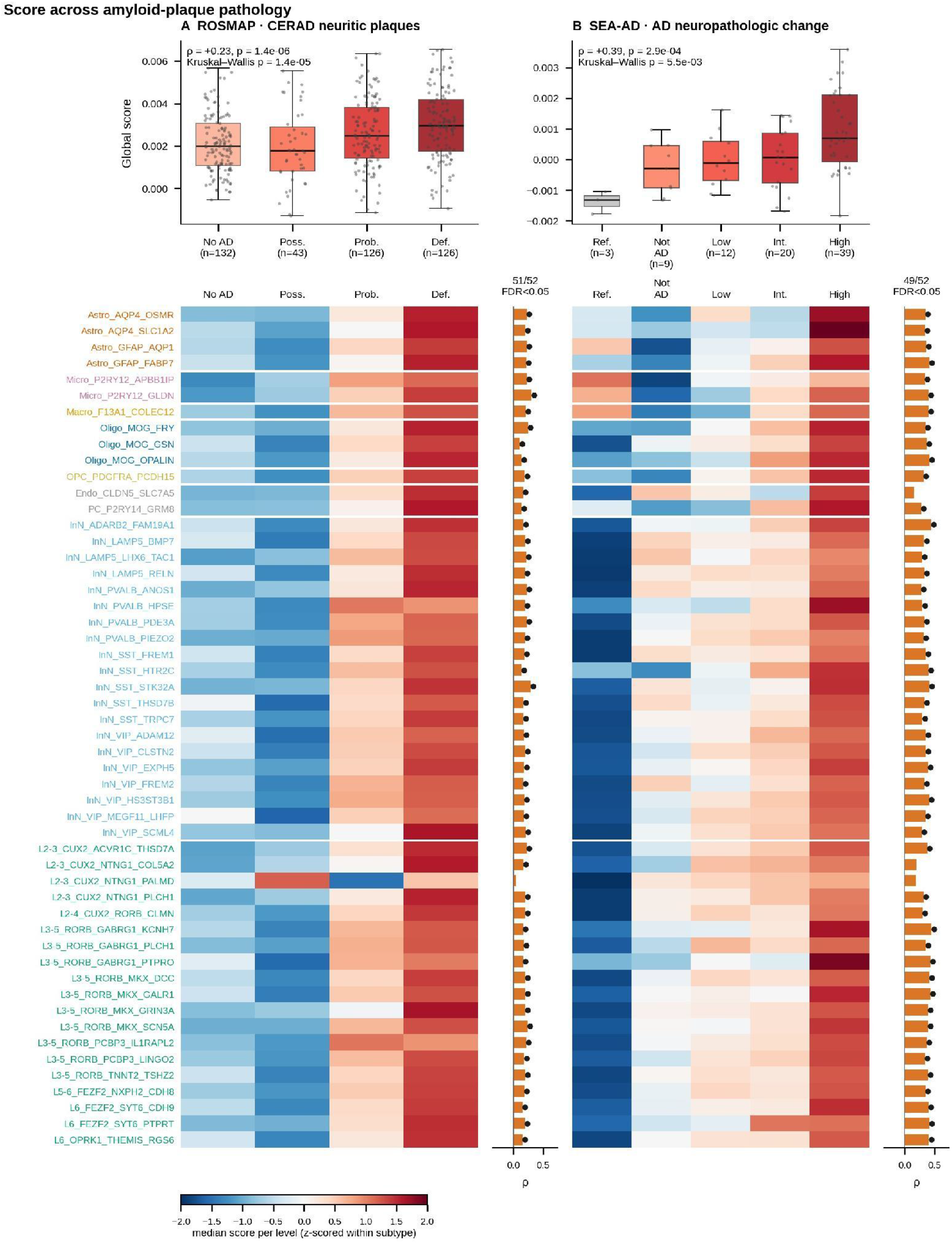
Disease score across amyloid-plaque pathology in both cohorts. (A) ROSMAP, CERAD neuritic-plaque score ordered by severity (No AD, Possible, Probable, Definite AD; i.e. the native ceradsc scale reversed). (B) SEA-AD, AD neuropathologic change (Not AD, Low, Intermediate, High). Top, global donor score (mean over subtypes) per level, with Spearman ρ against level rank and Kruskal–Wallis p. Bottom, median donor score per level for each of the 52 subtypes, z-scored within subtype (subtype names coloured by major cell type); right, per-subtype Spearman ρ against level rank; ●, BH-FDR < 0.05 across the 52 subtypes. SEA-AD Reference donors are shown but excluded from ρ and Kruskal–Wallis. Batch-corrected clinical scores: ROSMAP scored by SEA-AD references, SEA-AD scored by ROSMAP references.

**Supplementary Figure S7.**
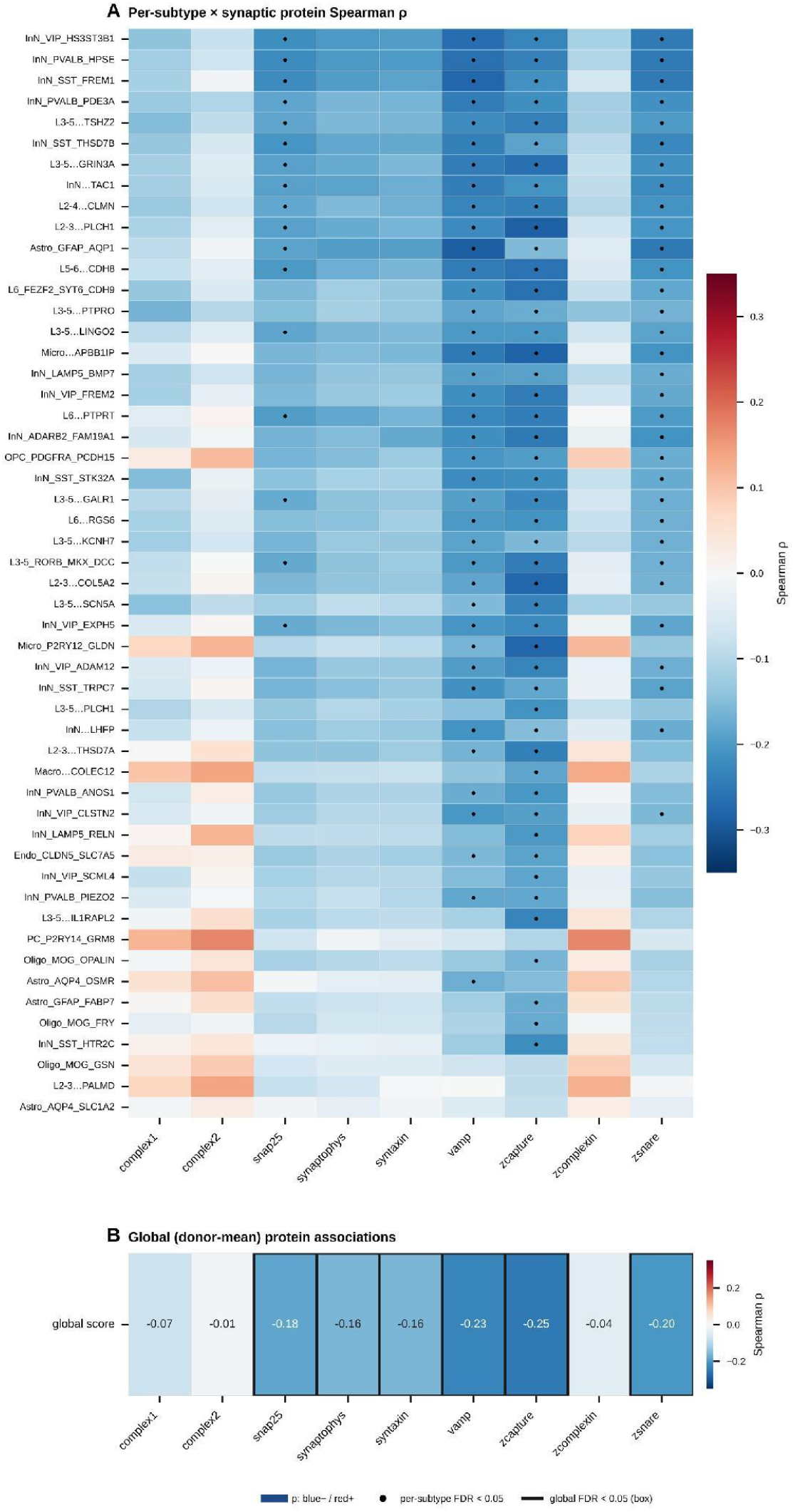
Synaptic-protein associations of the batch-corrected SEA-AD → ROSMAP score (194 ROSMAP donors with the targeted presynaptic panel). (A) Spearman ρ between each subtype’s donor score (rows) and complexin-1, complexin-2, SNAP-25, synaptophysin, syntaxin-1, VAMP and the capture, complexin and SNARE composites (columns); dots, per-protein BH-FDR < 0.05 across 52 subtypes. (B) Correlation with the global donor score; boxed, global FDR < 0.05. Negative associations are confined to presynaptic capture/SNARE proteins; complexins show none.

**Supplementary Figure S8.**
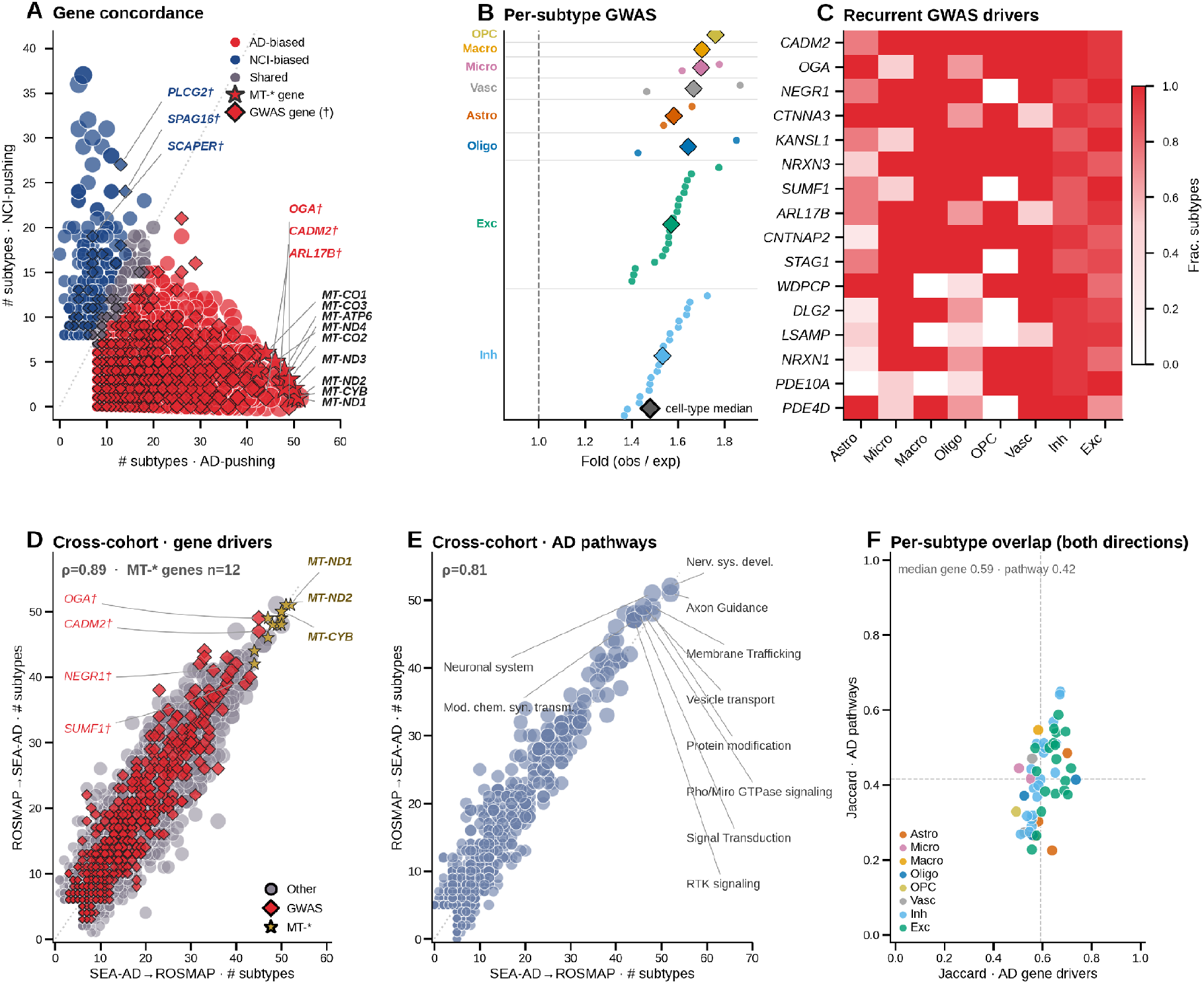
Gene importance for the reverse ROSMAP→SEA-AD disease score and its reproduction across directions. (A) Gene concordance (# subtypes AD- vs NCI-pushing); ★ = MT-* genes, ◆† = GWAS genes. (B) AD-GWAS fold enrichment per subtype (diamonds, cell-type median). (C) Recurrent GWAS drivers (fraction of subtypes per cell type). (D) Number of subtypes selecting each gene as a driver, SEA-AD→ROSMAP (x) vs ROSMAP→SEA-AD (y), for AD-pushing driver genes selected in at least six subtypes in either direction; ρ = 0.89 (0.94 over all AD-pushing drivers). (E) Same for AD pathways significant in at least five subtypes; ρ = 0.81 (0.74 over all AD pathways). (F) Per-subtype Jaccard overlap of AD-pushing driver genes (x) and pathways (y) between the two directions; dashed lines, medians.

**Supplementary Figure S9.**
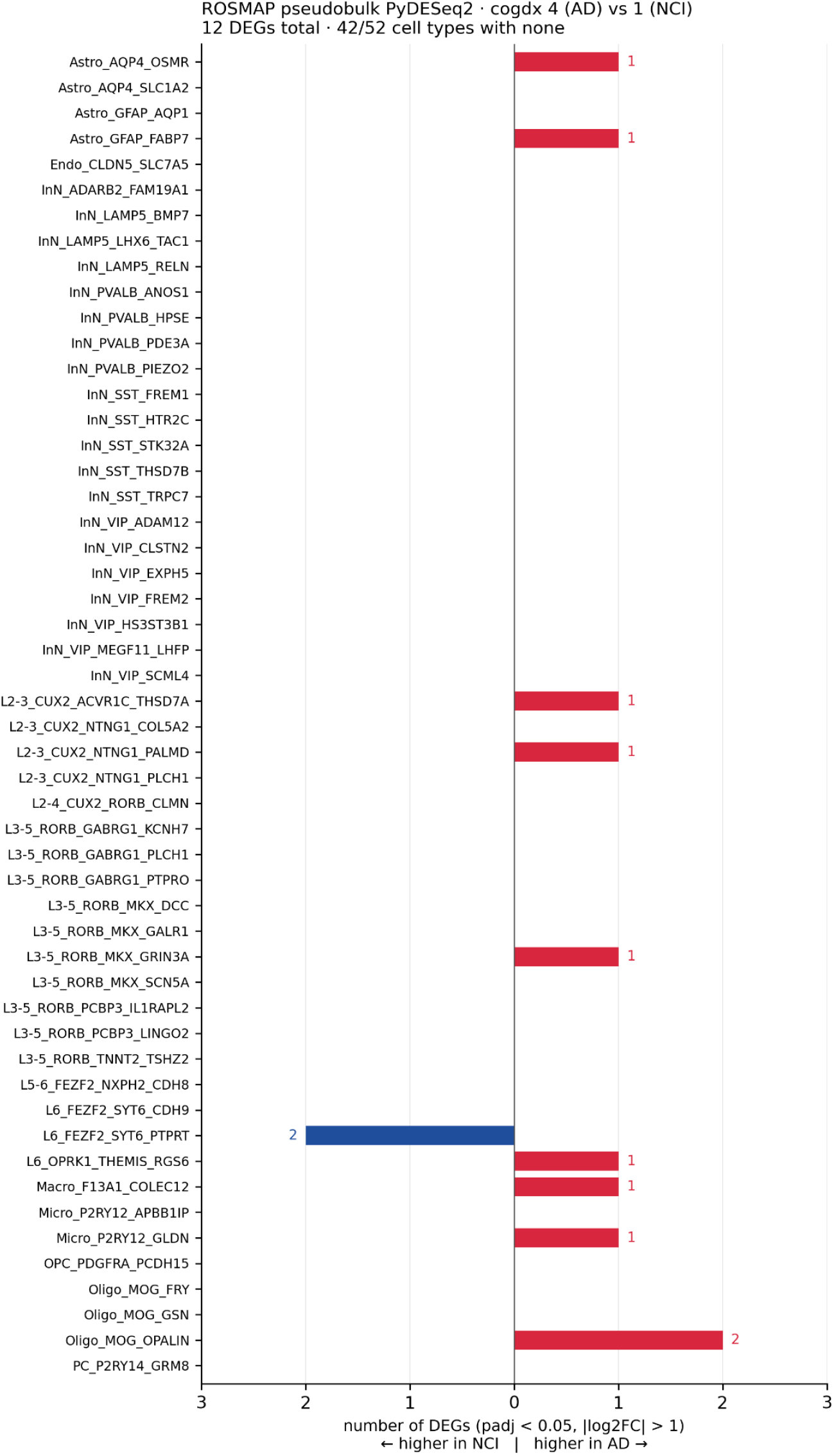
Few genes pass the standard differential-expression threshold between AD dementia and NCI in any of the 52 cell types. Donor-level pseudobulk differential expression in ROSMAP, comparing AD dementia (cogdx = 4) with no cognitive impairment (NCI; cogdx = 1) across 290 donors. Bars show the number of differentially expressed genes (DEGs; Benjamini-Hochberg adjusted p < 0.05 and |log2 fold change| > 1) in each cell type: higher in AD (red, right) or higher in NCI (blue, left). 42 of the 52 cell types have no DEGs.

**Supplementary Figure S10.**
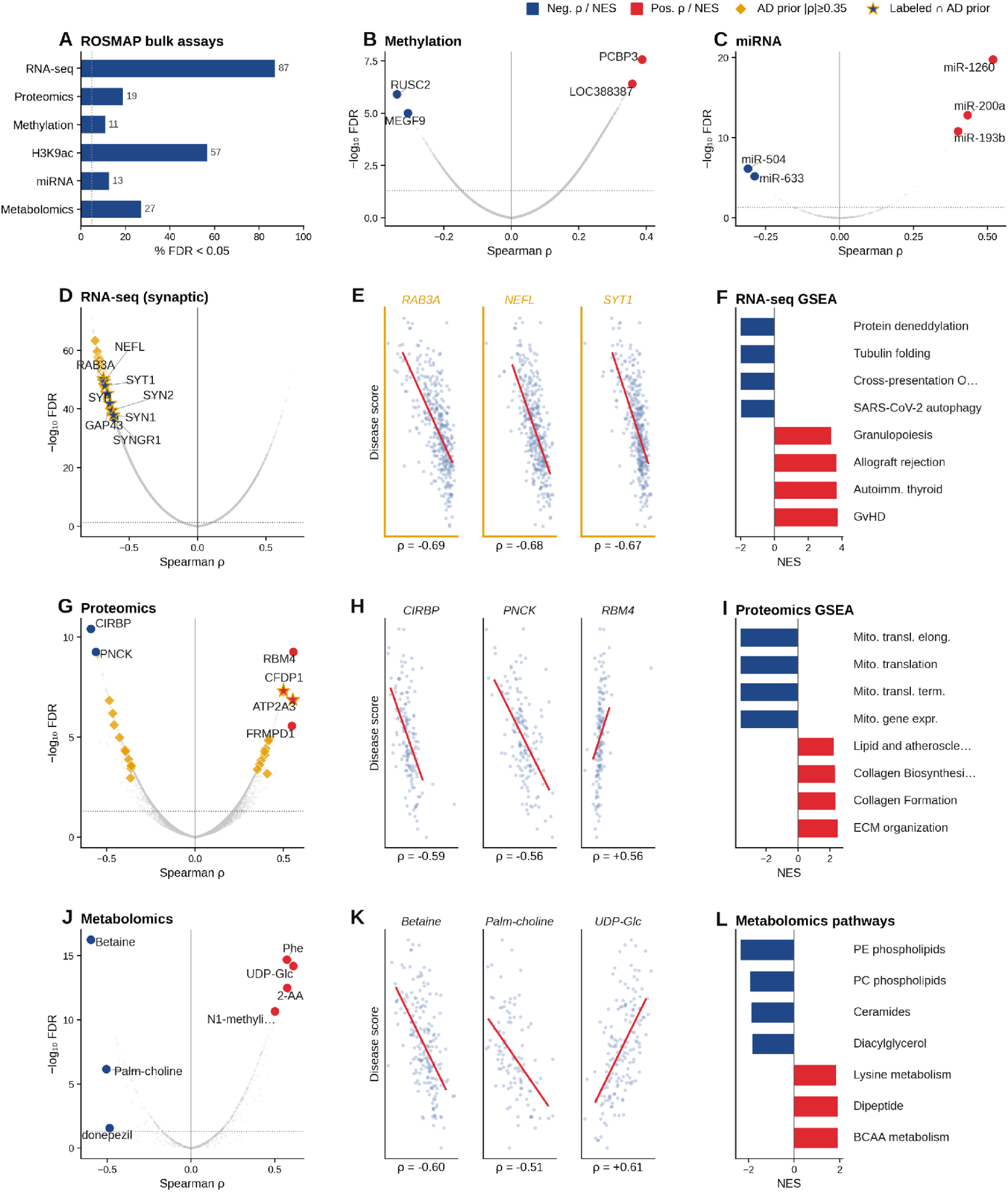
SEA-AD→ROSMAP clinical score against six ROSMAP bulk dorsolateral prefrontal cortex assays of the same donors (global batch-corrected donor score; Spearman correlation per feature). (A) Percentage of features at FDR < 0.05 after partial adjustment for age, sex and postmortem interval. (B–D, G, J) Volcano plots for methylation, miRNA, RNA-seq (synaptic genes labelled), proteomics and metabolomics; diamonds, AD-prior features with |ρ| ≥ 0.35; stars, labelled AD-prior features. (E, H, K) Exemplar features against the donor score. (F, I, L) Preranked GSEA (RNA-seq, proteomics) and Metabolon sub-pathway enrichment (metabolomics); blue, negative and red, positive normalised enrichment score.

**Supplementary Figure S11.**
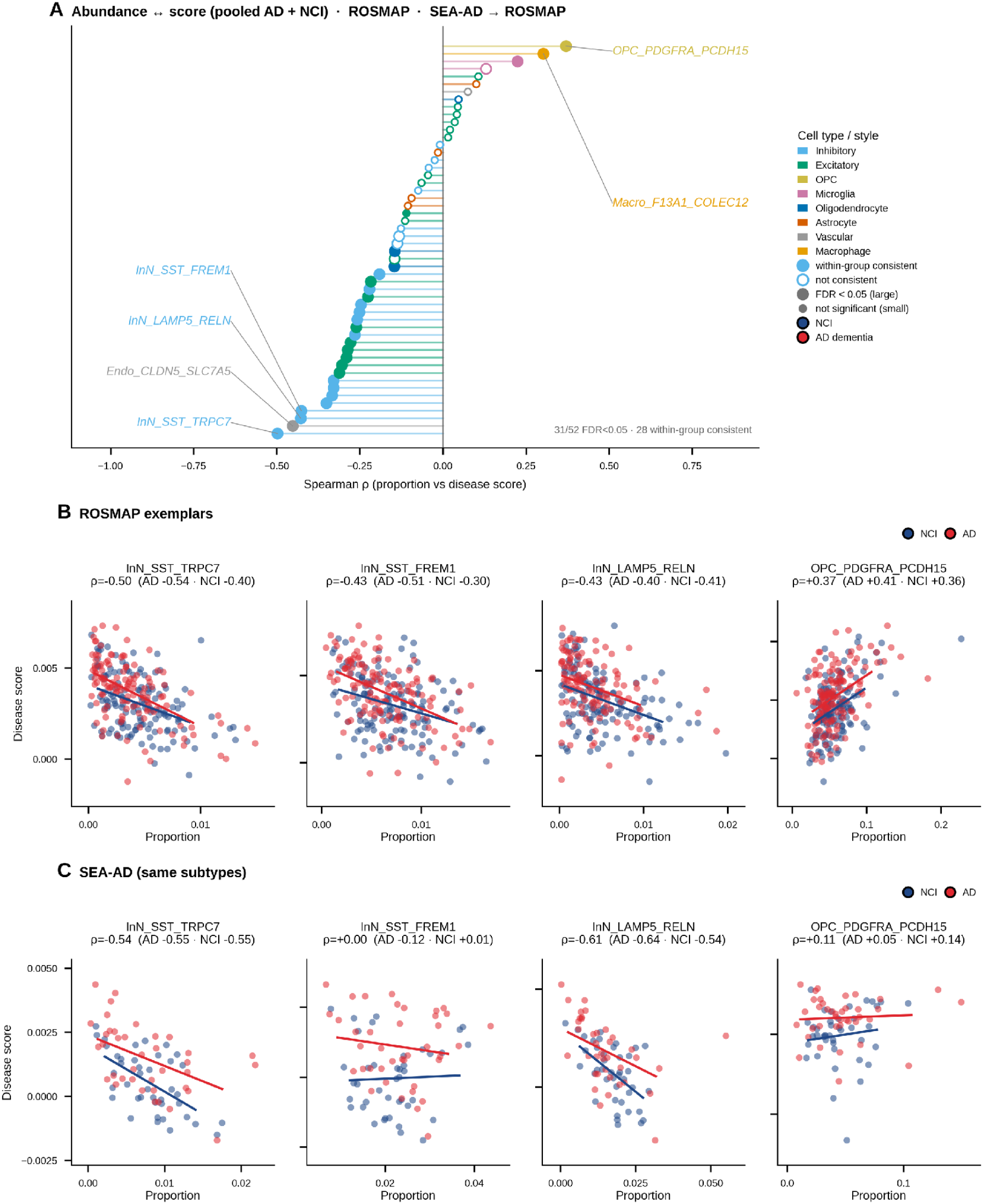
Cell-type abundance versus disease score. (A) ROSMAP composition: Spearman forest of subtype proportion vs batch-corrected SEA-AD→ROSMAP score (pooled AD + NCI donors); large markers, FDR < 0.05; filled, same-sign association within both AD and NCI donors; open, not consistent. (B) Exemplar within-AD and within-NCI proportion–score scatters in ROSMAP. (C) Same four subtypes in SEA-AD (ROSMAP→SEA-AD scores).

## Supplementary Tables

**Supplementary Table S1.** Bidirectional clinical disease-score discrimination after batch correction. Left: SEA-AD Dementia / No-dementia references score every ROSMAP cell (primary analysis). Right: ROSMAP AD / NCI references score every SEA-AD cell (reverse validation). AUC (area under the ROC curve) and FDR (Benjamini-Hochberg-corrected p-value) are computed on per-donor mean scores across 52 CellTypist subtypes. *SEA-AD scored cells use the same ComBat-corrected cross-cohort pipeline.

|  | **SEA-AD → ROSMAP (ROSMAP cell scores)** | **ROSMAP → SEA-AD (SEA-AD cell scores)** |
|---|---|---|
| Scored donors (binary clinical contrast) | 290 (146 NCI / 144 AD) | 80 (41 No dem. / 39 Dem.) |
| Average discrimination per cell subtype (mean AUC across 52 subtypes) | 0.64 | 0.73 |
| Cell subtypes with a statistically significant difference | 51/52 | 50/52 |
| Overall discrimination, all cell subtypes combined (global AUC) | 0.67 | 0.75 |
| Batch correction applied to | ROSMAP sequencing batch | ROSMAP reference construction* |

**Supplementary Table S2.** Per-subtype discrimination of clinical AD dementia in both directions. S→R, SEA-AD references scoring ROSMAP donors (cogdx 4, n = 144 vs cogdx 1, n = 146); R→S, ROSMAP references scoring SEA-AD donors (Dementia, n = 39 vs No dementia, n = 41). raw, uncorrected score; BC, ComBat batch-corrected score (score-side for S→R, reference-side for R→S). AUC and two-sided Mann–Whitney U on per-donor mean scores; BH-FDR across 52 subtypes. Sorted by S→R batch-corrected AUC.

| **Subtype** | **Class** | **S→R AUC raw** | **S→R AUC BC** | **S→R FDR BC** | **R→S AUC raw** | **R→S AUC BC** | **R→S Cohen's d BC** | **R→S FDR BC** |
|---|---|---|---|---|---|---|---|---|
| InN_PVALB_PDE3A | Inh | 0.681 | 0.687 | 2.2e-06 | 0.751 | 0.736 | 0.92 | 6.4e-04 |
| L3-5_RORB_MKX_SCN5A | Exc | 0.679 | 0.687 | 2.2e-06 | 0.757 | 0.734 | 0.91 | 6.4e-04 |
| L3-5_RORB_PCBP3_IL1RAPL2 | Exc | 0.667 | 0.674 | 7.8e-06 | 0.810 | 0.806 | 1.20 | 4.4e-05 |
| Astro_AQP4_OSMR | Astro | 0.677 | 0.674 | 2.0e-05 | 0.785 | 0.776 | 1.06 | 1.1e-04 |
| InN_VIP_SCML4 | Inh | 0.667 | 0.673 | 7.8e-06 | 0.689 | 0.679 | 0.64 | 0.007 |
| Oligo_MOG_FRY | Oligo | 0.669 | 0.671 | 7.8e-06 | 0.769 | 0.775 | 1.00 | 2.1e-04 |
| L3-5_RORB_MKX_DCC | Exc | 0.665 | 0.670 | 7.8e-06 | 0.801 | 0.799 | 1.17 | 4.4e-05 |
| L3-5_RORB_TNNT2_TSHZ2 | Exc | 0.669 | 0.670 | 7.8e-06 | 0.776 | 0.755 | 0.97 | 2.6e-04 |
| L6_FEZF2_SYT6_PTPRT | Exc | 0.654 | 0.669 | 7.8e-06 | 0.793 | 0.808 | 1.17 | 4.4e-05 |
| L3-5_RORB_GABRG1_KCNH7 | Exc | 0.656 | 0.663 | 1.5e-05 | 0.793 | 0.769 | 1.05 | 1.5e-04 |
| InN_PVALB_ANOS1 | Inh | 0.655 | 0.662 | 1.7e-05 | 0.707 | 0.700 | 0.73 | 0.003 |
| Astro_GFAP_FABP7 | Astro | 0.656 | 0.661 | 1.7e-05 | 0.768 | 0.743 | 0.95 | 5.0e-04 |
| InN_LAMP5_BMP7 | Inh | 0.657 | 0.661 | 1.7e-05 | 0.709 | 0.707 | 0.77 | 0.002 |
| InN_SST_STK32A | Inh | 0.651 | 0.661 | 1.7e-05 | 0.750 | 0.741 | 0.93 | 5.0e-04 |
| L3-5_RORB_MKX_GALR1 | Exc | 0.656 | 0.658 | 1.8e-05 | 0.774 | 0.762 | 1.03 | 2.0e-04 |
| L3-5_RORB_GABRG1_PTPRO | Exc | 0.648 | 0.657 | 1.9e-05 | 0.775 | 0.767 | 0.89 | 5.7e-04 |
| Micro_P2RY12_APBB1IP | Immune | 0.645 | 0.657 | 1.7e-05 | 0.692 | 0.670 | 0.60 | 0.010 |
| L5-6_FEZF2_NXPH2_CDH8 | Exc | 0.650 | 0.657 | 2.3e-05 | 0.724 | 0.744 | 0.90 | 5.0e-04 |
| L2-3_CUX2_NTNG1_PLCH1 | Exc | 0.652 | 0.656 | 2.3e-05 | 0.738 | 0.720 | 0.81 | 0.001 |
| L3-5_RORB_GABRG1_PLCH1 | Exc | 0.647 | 0.655 | 2.3e-05 | 0.759 | 0.741 | 0.93 | 5.0e-04 |
| Astro_AQP4_SLC1A2 | Astro | 0.653 | 0.654 | 2.1e-05 | 0.779 | 0.779 | 1.07 | 1.5e-04 |
| InN_VIP_MEGF11_LHFP | Inh | 0.646 | 0.652 | 2.9e-05 | 0.731 | 0.729 | 0.88 | 8.2e-04 |
| Micro_P2RY12_GLDN | Immune | 0.660 | 0.652 | 2.9e-05 | 0.750 | 0.697 | 0.73 | 0.003 |
| L2-3_CUX2_ACVR1C_THSD7A | Exc | 0.645 | 0.652 | 2.3e-05 | 0.811 | 0.772 | 1.06 | 1.4e-04 |
| Astro_GFAP_AQP1 | Astro | 0.649 | 0.651 | 2.9e-05 | 0.734 | 0.727 | 0.88 | 8.5e-04 |
| L3-5_RORB_MKX_GRIN3A | Exc | 0.643 | 0.649 | 2.9e-05 | 0.785 | 0.770 | 1.02 | 1.4e-04 |
| Macro_F13A1_COLEC12 | Immune | 0.644 | 0.648 | 2.9e-05 | 0.766 | 0.726 | 0.85 | 8.6e-04 |
| L3-5_RORB_PCBP3_LINGO2 | Exc | 0.644 | 0.646 | 5.6e-05 | 0.791 | 0.783 | 1.04 | 8.9e-05 |
| L2-4_CUX2_RORB_CLMN | Exc | 0.641 | 0.646 | 4.0e-05 | 0.751 | 0.744 | 0.89 | 5.0e-04 |
| L2-3_CUX2_NTNG1_COL5A2 | Exc | 0.638 | 0.643 | 7.0e-05 | 0.648 | 0.652 | 0.53 | 0.020 |
| InN_VIP_CLSTN2 | Inh | 0.638 | 0.642 | 7.0e-05 | 0.759 | 0.710 | 0.79 | 0.002 |
| InN_LAMP5_LHX6_TAC1 | Inh | 0.637 | 0.641 | 7.6e-05 | 0.694 | 0.689 | 0.72 | 0.005 |
| L6_FEZF2_SYT6_CDH9 | Exc | 0.630 | 0.637 | 1.8e-04 | 0.787 | 0.787 | 1.16 | 7.7e-05 |
| L6_OPRK1_THEMIS_RGS6 | Exc | 0.632 | 0.637 | 1.1e-04 | 0.814 | 0.784 | 1.14 | 8.4e-05 |
| InN_VIP_ADAM12 | Inh | 0.619 | 0.631 | 2.3e-04 | 0.738 | 0.730 | 0.85 | 7.6e-04 |
| InN_LAMP5_RELN | Inh | 0.626 | 0.631 | 3.5e-04 | 0.706 | 0.694 | 0.74 | 0.004 |
| Oligo_MOG_OPALIN | Oligo | 0.626 | 0.629 | 2.2e-04 | 0.827 | 0.828 | 1.31 | 2.4e-05 |
| InN_PVALB_PIEZO2 | Inh | 0.625 | 0.629 | 3.5e-04 | 0.715 | 0.716 | 0.77 | 0.001 |
| InN_PVALB_HPSE | Inh | 0.629 | 0.627 | 3.2e-04 | 0.724 | 0.682 | 0.67 | 0.006 |
| InN_VIP_HS3ST3B1 | Inh | 0.622 | 0.626 | 3.5e-04 | 0.740 | 0.724 | 0.88 | 9.6e-04 |
| InN_SST_TRPC7 | Inh | 0.617 | 0.625 | 5.2e-04 | 0.699 | 0.702 | 0.77 | 0.003 |
| InN_SST_THSD7B | Inh | 0.619 | 0.624 | 4.1e-04 | 0.719 | 0.699 | 0.73 | 0.003 |
| OPC_PDGFRA_PCDH15 | OPC | 0.620 | 0.623 | 3.5e-04 | 0.694 | 0.710 | 0.71 | 0.002 |
| InN_SST_FREM1 | Inh | 0.615 | 0.622 | 5.0e-04 | 0.747 | 0.735 | 0.90 | 6.4e-04 |
| InN_ADARB2_FAM19A1 | Inh | 0.620 | 0.622 | 6.3e-04 | 0.800 | 0.797 | 1.15 | 4.4e-05 |
| InN_VIP_EXPH5 | Inh | 0.611 | 0.618 | 7.7e-04 | 0.759 | 0.714 | 0.85 | 0.002 |
| Oligo_MOG_GSN | Oligo | 0.610 | 0.611 | 0.002 | 0.809 | 0.806 | 1.10 | 4.4e-05 |
| Endo_CLDN5_SLC7A5 | Vasc | 0.606 | 0.605 | 0.002 | 0.554 | 0.538 | 0.24 | 0.564 |
| PC_P2RY14_GRM8 | Vasc | 0.597 | 0.602 | 0.004 | 0.722 | 0.675 | 0.69 | 0.008 |
| InN_VIP_FREM2 | Inh | 0.593 | 0.600 | 0.004 | 0.734 | 0.667 | 0.64 | 0.012 |
| InN_SST_HTR2C | Inh | 0.574 | 0.589 | 0.015 | 0.736 | 0.732 | 0.91 | 8.5e-04 |
| L2-3_CUX2_NTNG1_PALMD | Exc | 0.532 | 0.534 | 0.318 | 0.638 | 0.580 | 0.31 | 0.401 |

**Supplementary Table S3.**
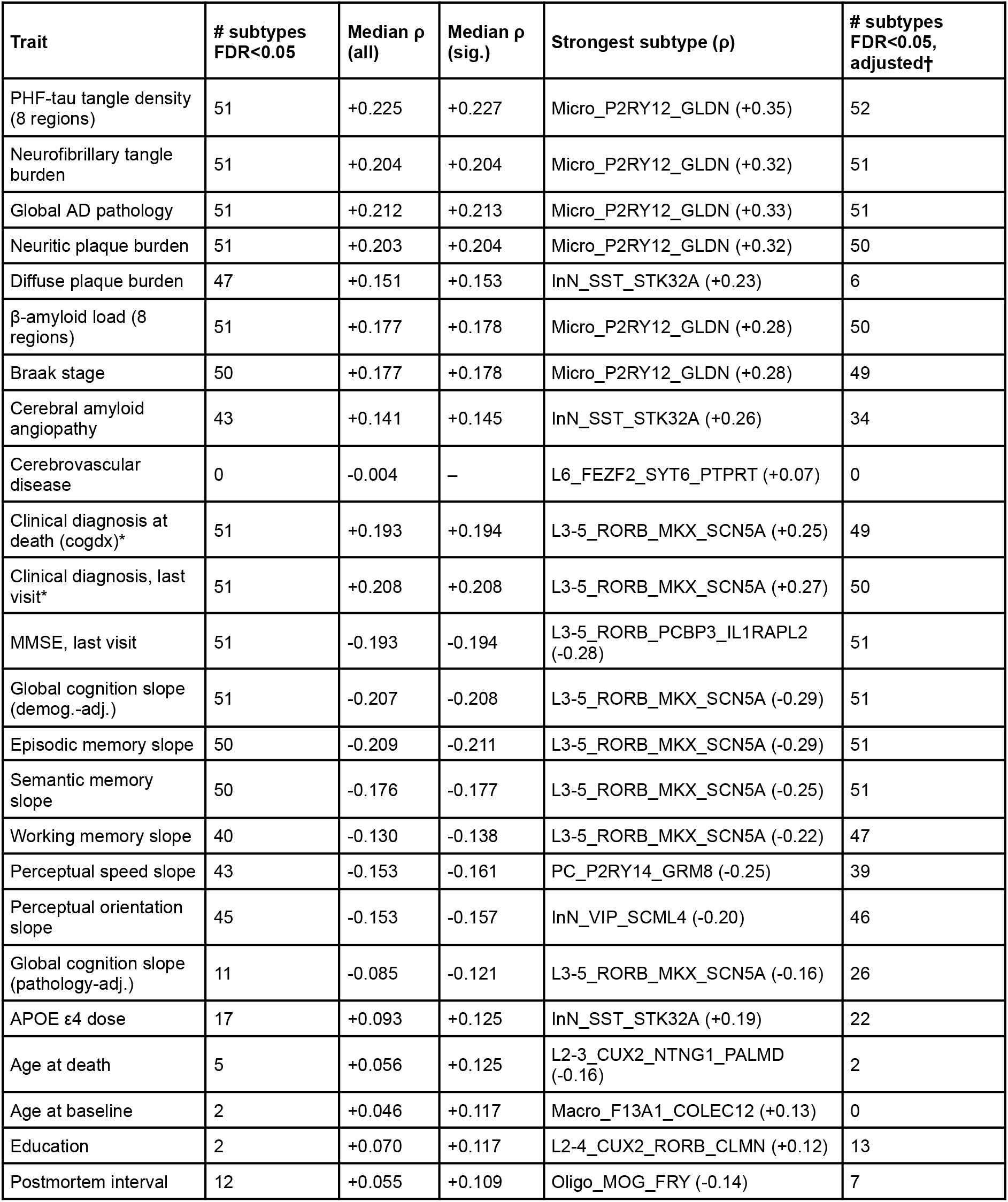
Association of the batch-corrected SEA-AD→ROSMAP score with ROSMAP donor traits (all 427 donors; per-subtype Spearman ρ, BH-FDR within the results table). *Partly circular: defines the clinical groups. †OLS score ∼ trait + age + sex + PMI + batch; count of subtypes with trait coefficient FDR < 0.05.

| **Trait** | **# subtypes FDR<0.05** | **Median ρ (all)** | **Median ρ (sig.)** | **Strongest subtype (ρ)** | **# subtypes FDR<0.05, adjusted†** |
|---|---|---|---|---|---|
| PHF-tau tangle density (8 regions) | 51 | +0.225 | +0.227 | Micro_P2RY12_GLDN (+0.35) | 52 |
| Neurofibrillary tangle burden | 51 | +0.204 | +0.204 | Micro_P2RY12_GLDN (+0.32) | 51 |
| Global AD pathology | 51 | +0.212 | +0.213 | Micro_P2RY12_GLDN (+0.33) | 51 |
| Neuritic plaque burden | 51 | +0.203 | +0.204 | Micro_P2RY12_GLDN (+0.32) | 50 |
| Diffuse plaque burden | 47 | +0.151 | +0.153 | InN_SST_STK32A (+0.23) | 6 |
| β-amyloid load (8 regions) | 51 | +0.177 | +0.178 | Micro_P2RY12_GLDN (+0.28) | 50 |
| Braak stage | 50 | +0.177 | +0.178 | Micro_P2RY12_GLDN (+0.28) | 49 |
| Cerebral amyloid angiopathy | 43 | +0.141 | +0.145 | InN_SST_STK32A (+0.26) | 34 |
| Cerebrovascular disease | 0 | -0.004 | – | L6_FEZF2_SYT6_PTPRT (+0.07) | 0 |
| Clinical diagnosis at death (cogdx)* | 51 | +0.193 | +0.194 | L3-5_RORB_MKX_SCN5A (+0.25) | 49 |
| Clinical diagnosis, last visit* | 51 | +0.208 | +0.208 | L3-5_RORB_MKX_SCN5A (+0.27) | 50 |
| MMSE, last visit | 51 | -0.193 | -0.194 | L3-5_RORB_PCBP3_IL1RAPL2 (-0.28) | 51 |
| Global cognition slope (demog.-adj.) | 51 | -0.207 | -0.208 | L3-5_RORB_MKX_SCN5A (-0.29) | 51 |
| Episodic memory slope | 50 | -0.209 | -0.211 | L3-5_RORB_MKX_SCN5A (-0.29) | 51 |
| Semantic memory slope | 50 | -0.176 | -0.177 | L3-5_RORB_MKX_SCN5A (-0.25) | 51 |
| Working memory slope | 40 | -0.130 | -0.138 | L3-5_RORB_MKX_SCN5A (-0.22) | 47 |
| Perceptual speed slope | 43 | -0.153 | -0.161 | PC_P2RY14_GRM8 (-0.25) | 39 |
| Perceptual orientation slope | 45 | -0.153 | -0.157 | InN_VIP_SCML4 (-0.20) | 46 |
| Global cognition slope (pathology-adj.) | 11 | -0.085 | -0.121 | L3-5_RORB_MKX_SCN5A (-0.16) | 26 |
| APOE ε4 dose | 17 | +0.093 | +0.125 | InN_SST_STK32A (+0.19) | 22 |
| Age at death | 5 | +0.056 | +0.125 | L2-3_CUX2_NTNG1_PALMD (-0.16) | 2 |
| Age at baseline | 2 | +0.046 | +0.117 | Macro_F13A1_COLEC12 (+0.13) | 0 |
| Education | 2 | +0.070 | +0.117 | L2-4_CUX2_RORB_CLMN (+0.12) | 13 |
| Postmortem interval | 12 | +0.055 | +0.109 | Oligo_MOG_FRY (-0.14) | 7 |

**Supplementary Table S4.** Targeted synaptic-protein measurements versus the batch-corrected SEA-AD→ROSMAP score (194 ROSMAP donors). Global ρ, Spearman correlation with the donor’s mean score over 52 subtypes; partial ρ, rank-partial correlation adjusted for age at death, sex and postmortem interval; per-subtype counts use BH-FDR across 52 subtypes.

| **Protein** | **n donors** | **Global ρ** | **FDR** | **Partial ρ (age/sex/PMI)** | **Partial FDR** | **# subtypes ρ<0, FDR<0.05** | **Median subtype ρ** |
|---|---|---|---|---|---|---|---|
| Vesicle-capture composite | 194 | -0.251 | 0.004 | -0.260 | 0.003 | 47 | -0.210 |
| SNARE composite | 194 | -0.205 | 0.013 | -0.223 | 0.006 | 32 | -0.170 |
| VAMP | 194 | -0.230 | 0.006 | -0.245 | 0.003 | 39 | -0.197 |
| Syntaxin-1 | 194 | -0.161 | 0.039 | -0.178 | 0.021 | 0 | -0.129 |
| SNAP-25 | 194 | -0.184 | 0.023 | -0.208 | 0.009 | 17 | -0.155 |
| Synaptophysin | 194 | -0.160 | 0.039 | -0.179 | 0.021 | 0 | -0.133 |
| Complexin-1 | 194 | -0.075 | 0.386 | -0.088 | 0.287 | 0 | -0.080 |
| Complexin-2 | 194 | -0.013 | 0.855 | -0.025 | 0.727 | 0 | -0.012 |
| Complexin composite | 194 | -0.039 | 0.664 | -0.054 | 0.514 | 0 | -0.032 |

**Supplementary Table S5.** Bulk dorsolateral prefrontal cortex multi-omics versus the global batch-corrected SEA-AD→ROSMAP score. % FDR<0.05, fraction of features with BH-FDR < 0.05 (Spearman), unadjusted or adjusted (partial Spearman) for age, sex and PMI. Reproducible features, FDR < 0.05 with the same sign under both clinical- and CERAD-defined SEA-AD references. % kept, fraction of reproducible features that stay FDR < 0.05 with the same sign after residualizing score and feature on seven-class cell-type composition, age, sex and PMI. Last column, median |ρ| across composition-adjusted features with the continuous score, cogdx and ceradsc, respectively.

| **Assay** | **Donors** | **Features** | **% FDR<0.05 (unadjusted)** | **% FDR<0.05 (adj. age/sex/PMI)** | **Reproducible features** | **% kept after composition adj.** | **Median \|ρ\| adj.: score /** cogdx **/ ceradsc** |
|---|---|---|---|---|---|---|---|
| RNA-seq | 370 | 18,291 | 87.2 | 87.2 | – | – | 0.29 / 0.08 / 0.11 |
| TMT proteomics | 147 | 8,817 | 19.7 | 19.0 | – | – | 0.09 / 0.08 / 0.07 |
| 450K methylation | 348 | 420,132 | 11.8 | 10.9 | – | – | 0.04 / 0.04 / 0.04 |
| H3K9ac ChIP-seq | 312 | 26,384 | 55.9 | 56.7 | – | – | 0.12 / 0.06 / 0.05 |
| miRNA | 313 | 309 | 11.3 | 12.6 | – | – | 0.05 / 0.05 / 0.05 |
| Metabolon HD4 | 191 | 1,055 | 28.2 | 27.2 | – | – | 0.12 / 0.08 / 0.08 |

**Supplementary Table S6.** Differential cell-type abundance between AD dementia and control donors. ROSMAP, cogdx 4 (n = 139) vs cogdx 1 (n = 146); SEA-AD, Dementia (n = 39) vs No dementia (n = 41); donors with ≥ 200 cells. log₂FC, log₂ ratio of mean subtype proportions; MWU FDR, Mann–Whitney U on proportions; adj. FDR, OLS of centered log-ratio abundance on group + age + sex + PMI (+ batch in ROSMAP). BH-FDR across 52 subtypes. Sorted by ROSMAP MWU FDR.

| **Subtype** | **ROSMAP log<sub>2</sub>FC** | **ROSMAP MWU FDR** | **ROSMAP adj. FDR** | **SEA-AD log<sub>2</sub>FC** | **SEA-AD MWU FDR** | **SEA-AD adj. FDR** |
|---|---|---|---|---|---|---|
| InN_SST_STK32A | -0.36 | 0.020 | 0.082 | -0.17 | 0.326 | 0.394 |
| InN_SST_HTR2C | -0.53 | 0.020 | 0.082 | -0.39 | 0.191 | 0.064 |
| InN_SST_TRPC7 | -0.35 | 0.020 | 0.082 | -0.12 | 0.464 | 0.431 |
| InN_SST_FREM1 | -0.24 | 0.083 | 0.085 | +0.09 | 0.521 | 0.705 |
| L6_FEZF2_SYT6_CDH9 | -0.28 | 0.084 | 0.102 | -0.20 | 0.304 | 0.291 |
| InN_LAMP5_RELN | -0.38 | 0.145 | 0.082 | -0.27 | 0.146 | 0.289 |
| InN_VIP_ADAM12 | -0.22 | 0.146 | 0.341 | -0.08 | 0.589 | 0.431 |
| L6_OPRK1_THEMIS_RGS6 | +0.29 | 0.163 | 0.460 | -0.01 | 0.934 | 0.916 |
| Astro_AQP4_OSMR | -0.55 | 0.265 | 0.460 | +0.64 | 0.604 | 0.435 |
| L5-6_FEZF2_NXPH2_CDH8 | -0.18 | 0.265 | 0.460 | -0.18 | 0.464 | 0.431 |
| L3-5_RORB_PCBP3_LINGO2 | -0.19 | 0.290 | 0.460 | +0.14 | 0.589 | 0.768 |
| InN_PVALB_ANOS1 | -0.16 | 0.400 | 0.469 | +0.28 | 0.241 | 0.536 |
| L3-5_RORB_GABRG1_PLCH1 | +0.16 | 0.423 | 0.460 | +1.06 | 0.004 | 0.004 |
| InN_VIP_MEGF11_LHFP | -0.17 | 0.444 | 0.596 | -0.25 | 0.188 | 0.143 |
| Oligo_MOG_GSN | +0.04 | 0.444 | 0.953 | -0.24 | 0.289 | 0.431 |
| Micro_P2RY12_GLDN | +0.18 | 0.444 | 0.834 | +0.98 | 0.004 | 0.004 |
| L3-5_RORB_TNNT2_TSHZ2 | -0.12 | 0.460 | 0.460 | +0.13 | 0.737 | 0.626 |
| L2-3_CUX2_NTNG1_PLCH1 | -0.11 | 0.485 | 0.725 | -0.01 | 0.811 | 0.963 |
| Oligo_MOG_FRY | -0.16 | 0.534 | 0.995 | -0.12 | 0.642 | 0.525 |
| L2-3_CUX2_NTNG1_COL5A2 | -0.14 | 0.538 | 0.460 | -0.50 | 0.146 | 0.143 |
| InN_LAMP5_BMP7 | -0.10 | 0.591 | 0.569 | +0.33 | 0.146 | 0.064 |
| InN_LAMP5_LHX6_TAC1 | -0.13 | 0.591 | 0.460 | -0.23 | 0.188 | 0.143 |
| InN_VIP_CLSTN2 | -0.08 | 0.591 | 0.725 | -0.01 | 0.799 | 0.916 |
| InN_SST_THSD7B | +0.10 | 0.591 | 0.510 | +0.27 | 0.146 | 0.143 |
| L2-4_CUX2_RORB_CLMN | -0.05 | 0.591 | 0.659 | -0.25 | 0.191 | 0.244 |
| L2-3_CUX2_ACVR1C_THSD7A | -0.08 | 0.591 | 0.834 | -0.13 | 0.188 | 0.361 |
| InN_PVALB_PIEZO2 | -0.11 | 0.591 | 0.856 | +0.23 | 0.464 | 0.425 |
| InN_PVALB_PDE3A | -0.09 | 0.591 | 0.460 | -0.32 | 0.214 | 0.244 |
| Endo_CLDN5_SLC7A5 | -0.12 | 0.591 | 0.564 | +0.11 | 0.558 | 0.643 |
| InN_PVALB_HPSE | +0.05 | 0.591 | 0.811 | +0.24 | 0.219 | 0.156 |
| InN_ADARB2_FAM19A1 | -0.15 | 0.591 | 0.564 | +0.03 | 0.611 | 0.934 |
| Astro_AQP4_SLC1A2 | +0.10 | 0.591 | 0.834 | +0.89 | 0.191 | 0.162 |
| OPC_PDGFRA_PCDH15 | -0.03 | 0.591 | 0.834 | +0.06 | 0.954 | 0.908 |
| Oligo_MOG_OPALIN | +0.05 | 0.591 | 0.725 | -0.36 | 0.216 | 0.202 |
| L3-5_RORB_MKX_SCN5A | +0.07 | 0.591 | 0.460 | +0.41 | 0.191 | 0.143 |
| L6_FEZF2_SYT6_PTPRT | +0.13 | 0.591 | 0.674 | -0.05 | 0.804 | 0.789 |
| InN_VIP_SCML4 | -0.09 | 0.591 | 0.811 | +0.26 | 0.249 | 0.143 |
| InN_VIP_HS3ST3B1 | -0.12 | 0.591 | 0.834 | -0.12 | 0.485 | 0.394 |
| L3-5_RORB_MKX_GALR1 | +0.02 | 0.608 | 0.953 | +0.41 | 0.167 | 0.143 |
| Astro_GFAP_AQP1 | +0.08 | 0.608 | 0.953 | -0.10 | 0.737 | 0.690 |
| InN_VIP_FREM2 | -0.07 | 0.623 | 0.953 | -0.09 | 0.737 | 0.478 |
| L3-5_RORB_GABRG1_KCNH7 | +0.01 | 0.648 | 0.659 | +0.68 | 0.174 | 0.143 |
| L3-5_RORB_GABRG1_PTPRO | -0.10 | 0.662 | 0.709 | -0.21 | 0.804 | 0.589 |
| L3-5_RORB_MKX_GRIN3A | +0.04 | 0.662 | 0.923 | -0.11 | 0.464 | 0.536 |
| InN_VIP_EXPH5 | -0.06 | 0.870 | 0.890 | -0.13 | 0.331 | 0.445 |
| L3-5_RORB_PCBP3_IL1RAPL2 | +0.07 | 0.870 | 0.890 | +0.65 | 0.775 | 0.445 |
| L2-3_CUX2_NTNG1_PALMD | +0.07 | 0.880 | 0.460 | -1.23 | 0.188 | 0.089 |
| Micro_P2RY12_APBB1IP | -0.01 | 0.904 | 0.800 | -0.03 | 0.737 | 0.926 |
| Astro_GFAP_FABP7 | +0.01 | 0.975 | 0.736 | +0.00 | 0.775 | 0.934 |
| L3-5_RORB_MKX_DCC | -0.02 | 0.975 | 0.953 | +0.34 | 0.146 | 0.089 |
| Macro_F13A1_COLEC12 | -0.14 | 0.975 | 0.596 | +0.77 | 0.146 | 0.064 |
| PC_P2RY14_GRM8 | +0.02 | 0.975 | 0.460 | +0.47 | 0.464 | 0.288 |

